# Contrastive Dual Encoders Enable Ultrafast Proteome-Wide Antigen Presentation Prediction across Population-Scale HLA Diversity

**DOI:** 10.64898/2026.11.29.770000

**Authors:** Bingsong Zeng, Nuoya Yang, Shuo Wang, Jae Won Choi, Doeun Kim, Bingxu Liu, David Baker, Bingfei Yu, Ruishan Liu

## Abstract

Nearly every human cell displays short peptides on cell surface for T cell recognition by human leukocyte antigen class I (HLA-I), the most polymophic gene in human genome. Predicting which peptide are presented at proteome-scale across populational-wide HLA diversity remains challenging because existing models repeatedly evaluate peptide–HLA pairs and experimental data are limited for many alleles. Here we use encoders fine-tuned from ESM-2 protein language model to develop EPIC, a contrastive dual-encoder framework that learns reusable peptide and HLA representations and scores their compatibility through embedding similarity. EPIC achieves state-of-the-art accuracy while reducing large-scale screening times by 100-1000 fold. The learned HLA representation space recapitulated established supertypes, canonical binding motifs and cross-supertype relationships, enabling zero-shot generalization to unseen and rare HLA alleles. Across the HIV proteome and 795 HLA alleles that cover global population, EPIC identifies conserved epitopes with population-stratified coverage for equitable vaccine design. By scanning 3.5 million tumor somatic mutations, EPIC uncovers positional principles governing how point mutations reshape antigen presentation across distinct HLA alleles and stratifies patients who may benefit neoantigen vaccines by their HLA haplotype. By scanning the human proteome, EPIC nominates cross-reactive self-antigens for artificial intelligence (AI)-designed de novo pMHC binders that target tumor antigens WT1 and MART1. We experimentally validated them in a pooled T cell activity screen to uncover off-target self-antigens presented from vital healthy tissues. Together, EPIC establishes an ultrafast, scalable and interpretable foundation for proteome-wide and population-scale antigen-presentation analysis, facilitating vaccine design for cancer and infectious diseases, patient stratification and safety assessment of immunotherapy.

## Introduction

Major Histocompatibility Complex Class I (MHC-I) molecules are central to adaptive immunity, presenting intracellular peptides (termed as antigens) on the cell surface for recognition by cytotoxic CD8+ T lymphocytes^1,2^. T cells utilize their T cell receptors (TCRs) to detect peptide-MHC (pMHC) complexes derived from invading pathogens or malignant cells, enabling the targeted elimination of infected or transformed cells^3,4^. Consequently, accurate identification of MHC-presented antigens represents the critical enabling step in modern immunotherapy^5–7^, underpinning the rational design of vaccines for infectious diseases^8–10^, cancer^11–13^, and autoimmune diseases^14–16^, as well as the discovery and engineering of therapeutic TCRs^17–19^. While experimental characterization of the immunopeptidome by mass spectrometry (MS) provides the principal direct experimental approach^5,7^, computational prediction of antigen presentation offers a rapid, scalable alternative to accelerate immunotherapy development^20–24^. The field has made substantial progress with tools such as NetMHCpan^25^, MHCflurry^21^, and MUNIS^23^, achieving strong predictive performance on well-characterized alleles. Yet, realizing the full potential of antigen presentation prediction is fundamentally limited by two intersecting challenges that current tools cannot simultaneously address.

The first challenge is MHC polymorphism in human populations. HLA (human leukocyte antigen), the human version of MHC, is the most polymorphic genes in the human genome, with over 30,000 class I alleles catalogued to date and dramatic allele frequency variation across ethnic and geographic populations^26–29^. This extraordinary diversity reflects millions of years of co-evolution between the human immune system and the pathogen landscape, encoding a rich biochemical repertoire of peptide-binding specificities^30–33^. Yet it has led to a profound inequity in immunotherapy: about 90% of TCR-T cell therapy trials restrict enrollment to patients expressing an allele of HLA-A*02 serotype, in which half of these trials require HLA-A*02:01^34,35^. Consequently, different racial groups show varying degree of eligibility for HLA-based trials: 53.0% of European Caucasian but only 33.0% of African and 36.3% of Asian and Pacific Islander populations^35^. Thus, achieving accurate antigen presentation prediction across this full HLA diversity including the rare and population-specific alleles for which experimental data remain scarce is essential for developing immunotherapies that serve all of humanity.

The second challenge is proteome-scale inference. Proteome-scale identification of presented antigens across the full HLA allele landscape demands evaluating hundreds of millions of peptide candidates against hundreds of alleles simultaneously. Such large-scale screening is particularly critical for designing vaccines that maintain epitope coverage across rapidly evolving and genetically diverse pathogens^36,37^, for prioritizing potentially immunogenic tumor neoantigens among diverse tumor somatic alterations^5,6,38^, and for proteome-wide screening of TCR cross-reactivity to prevent fatal off-target toxicity in T cell therapy^19,39,40^. Existing in silico methods such as NetMHCpan^25^, MHCflurry^21^, and TransPHLA^22^ score each peptide–MHC pair separately, such that the number of model evaluations scales with the product of the numbers of peptides and alleles. Consequently, evaluating all human proteome 9-mer peptides against a single patient’s six HLA alleles alone requires over 180 million pairwise predictions, and the burden scales multiplicatively across patient cohorts and diverse HLA haplotypes, rendering these most clinically important applications computationally prohibitive with existing tools.

To address these challenges, we hypothesize that peptide–MHC presentation can be modeled by decoupling sequence representation learning from pairwise compatibility scoring. Conventional joint-encoding models treat each peptide–MHC pair as a separate input, forcing the model to repeatedly reprocess the same peptide and MHC sequences across millions of candidate combinations^21–23,25,41,42^. In contrast, a dual-encoder architecture maps peptides and MHC alleles independently into a shared embedding space, where pairwise presentation scores are derived from the similarity between the two representations. This formulation is naturally suited to both sources of complexity: MHC polymorphism can be represented as a continuous landscape of sequence-derived binding preferences generalizable to rare and unseen alleles, while proteome-scale inference can reuse each peptide and MHC embedding across all comparisons. Supervised contrastive learning provides the training objective needed to organize this space, pulling presented peptide–MHC pairs together while pushing non-presented pairs apart^43^. Under this framework, scalability and accuracy arise from the same principle: biologically meaningful peptide and MHC embeddings are learned once, reused broadly, and compared efficiently without requiring a separate neural-network forward pass for every peptide–MHC pair.

To realize this hypothesis, we introduce EPIC (**<u>E</u>**mbedded **<u>P</u>**eptide and MHC dual encoders for in silico **I**mmunopeptidome **<u>C</u>**omputation), a contrastive learning dual-encoder framework that fine-tunes the ESM-2 protein language model^44^ through low-rank adaptation (LoRA)^45^. EPIC reduces the number of sequence-encoder evaluations from O(m×n) to O(m+n), where m and n denote the numbers of unique peptides and MHC alleles. After embeddings are generated, all peptide–MHC compatibility scores are obtained through a single matrix multiplication between peptide and MHC embedding matrices, an operation that is computationally negligible compared with repeated protein language model forward passes. This design yields a 100–1000 fold empirical speedup over existing joint-encoding methods while maintaining predictive accuracy. The resulting embedding space recapitulates HLA supertype organization and captures cross-supertype binding relationships, supporting accurate zero-shot prediction for rare and unseen alleles. We further demonstrate that EPIC enables three classes of immunological analysis that are computationally intractable at scale with existing methods: proteome-wide discovery of pan-allelic, population-equitable HIV vaccine epitopes; genotype-aware prioritization of tumor neoantigens across 3.5 million human somatic mutations and 795 HLA alleles in under four hours; and comprehensive human proteome cross-reactivity screening for therapeutic safety, experimentally validated against artificial intelligence (AI)-designed pMHC binders. Together, EPIC provides a scalable computational platform for antigen-presentation prediction across diverse HLA backgrounds, thereby accelerating the development of vaccines and immunotherapies across diverse human populations.

## Results

### EPIC: A contrastive dual-encoder framework with state-of-the-art accuracy, scalable inference, and biological interpretability

EPIC adopts a dual-encoder architecture that decouples peptide and MHC embedding generation while preserving their presentation compatibility within a shared latent space (Fig. 1a, Supplementary Fig. 1a). Each encoder is initialized from the ESM-2 protein language model^44^, pretrained on diverse protein sequences, and adapted to antigen presentation through parameter-efficient LoRA^45^. The encoder outputs are projected into 32-dimensional L2-normalized embeddings, where the cosine similarity between peptide and MHC embeddings is computed. The cosine similarity is then ranked against a background peptide set to determine presentation ranking. Training uses supervised contrastive learning^43^, which attracts embeddings of experimentally verified peptide–MHC pairs while repelling non-binding combinations (Fig. 1b), shaping a continuous space in which MHC alleles with similar binding specificities cluster together.

**Figure 1.**
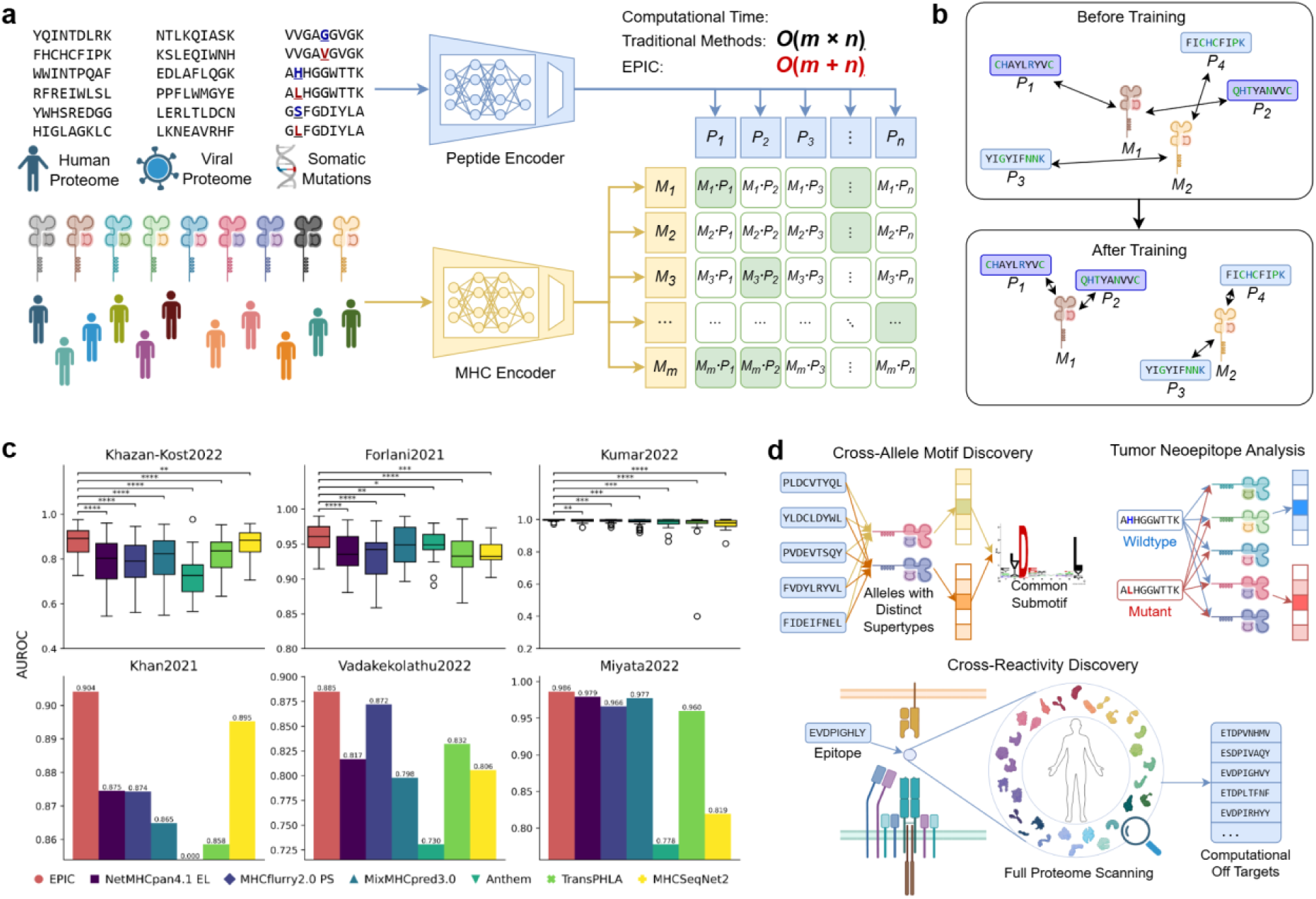
Overview of architecture design and benchmark performance of EPIC. a, Model architecture of EPIC, which features an MHC encoder (yellow) and a peptide encoder (blue). Each encoder generates embeddings independently, whose cosine similarity is then computed via a single matrix multiplication. b, Contrastive learning training of EPIC, where embeddings of epitopes are pulled closer to those of the corresponding MHC (connected by arrows). c, Summary of performance of EPIC and six comparison methods on six independent evaluation datasets. Statistical significance of performance difference in the three multi-allelic evaluation datasets was assessed by two-sided Wilcoxon signed-rank tests. Significance level marks: ns P ≥ 0.05; * P < 0.05; ** P < 0.01; *** P < 0.001; **** P < 0.0001. d, Schematic of EPIC’s application to three downstream tasks.

We evaluated EPIC’s predictive accuracy across six benchmark datasets encompassing both mono-allelic and multi-allelic experimental conditions, spanning diverse peptide sources, HLA allele distributions, and experimental methodologies (Fig. 1c, Supplementary Fig. 1b). For all benchmark datasets, overlapping pMHC pairs with EPIC’s training data were removed. All comparison models were evaluated as-is without re-training, so it is possible that some comparison models have overlapping training data with the evaluation datasets, potentially putting EPIC at a disadvantage. Across all benchmarks, EPIC consistently achieved the highest or near-highest scores in four metrics, including area under the receiver operating characteristic curve (AUROC), area under the precision-recall curve (AUPRC), positive predictive value (PPV), and Boltzmann-enhanced discrimination of receiver operating characteristic (BEDROC)^46^, generally outperforming six well-established predictors including NetMHCpan 4.1^25^, MHCflurry 2.0^21^, MixMHCpred 3.0^47^, Anthem^48^, TransPHLA^22^, and MHCSeqNet2^41^. The Khazan-Kost2022 dataset^49^ revealed a particularly informative performance pattern, where EPIC exhibited a markedly tighter AUROC distribution with elevated median and substantially reduced variance relative to all competing methods (Fig. 1c). This compact performance distribution indicates that EPIC maintains stable predictive accuracy even for HLA alleles supported by limited experimental evidence, a critical property for population-scale applications where many individuals express rare or understudied alleles. The Forlani2021 benchmark^50^, which emphasizes immunopeptidomics-derived ligands bearing post-translational modifications, demonstrated EPIC’s capacity to capture subtle physicochemical perturbations, achieving a significantly higher mean AUROC that suggests the ESM-2-derived representations encode fine-grained biochemical features influencing peptide stability and elution patterns (Fig. 1c). By encoding peptides and alleles independently, EPIC reduces the number of sequence-encoder evaluations from quadratic O(m×n) to linear O(m+n), yielding a 100–1000× speedup over methods that score each pair jointly (Supplementary Fig. 1a). Together with its predictive performance and interpretable embedding space, this enables proteome-scale and population-wide prediction across three biological contexts including pathogen vaccine discovery, tumor neoantigen prioritization, and cross-reactivity screening for therapeutic safety of TCR and AI-designed pMHC binders (Fig. 1d).

### EPIC embeddings capture HLA supertype organization and cross-supertype binding motifs

To assess whether the learned embeddings reflect genuine biological relationships, we examined the structure and generalization of EPIC’s HLA representation space. Uniform Manifold approximation and projection (UMAP)^51^ visualization of the learned HLA embeddings revealed distinct clusters that closely matched established supertypes defined by peptide binding motifs (Fig. 2a) and independently confirmed by structural classifications based on experimentally determined 3D structures (Fig. 2b). Because EPIC was trained solely on HLA pseudosequences without structural supervision, this faithful recapitulation of supertype organization indicates that the encoder infers biochemical and conformational similarity directly from amino acid sequence.

**Figure 2.**
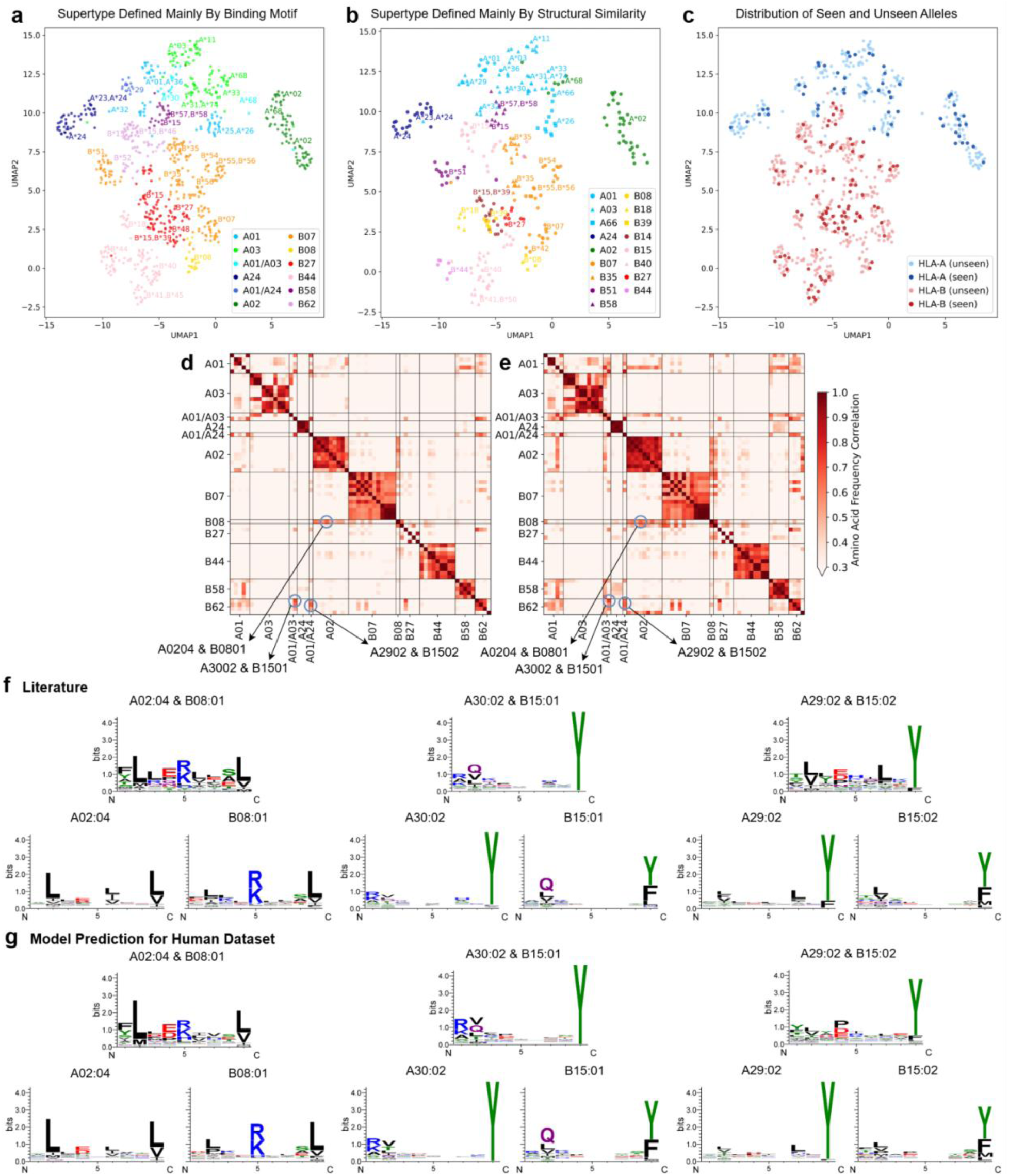
EPIC learns biologically meaningful embeddings of HLA alleles and faithfully reconstructs shared motifs between alleles of distinct loci. a-c, UMAP clustering of HLA embeddings generated by EPIC, colored by supertypes defined mainly by binding motifs (a) or by 3D structure similarity (b), and by whether the alleles are in the training data of EPIC (c). d-e, Pairwise allele correlation reported by Sarkizova et al.^53^ (d) and predicted by EPIC using the same peptidome dataset (e). f-g, Common submotifs of three example pairs of HLA alleles built by the peptidome dataset (f) and predicted by EPIC (g). For each pair of alleles, the top plot shows the shared motif of two alleles, while the bottom two plots show the motifs of each individual allele.

To distinguish generalization from memorization, we examined whether alleles absent from training data integrated into the learned manifold. Most visualized alleles were unseen during training, yet they seamlessly mapped into the correct supertype clusters alongside seen alleles (Fig. 2c), demonstrating generalization rather than memorization of allele identities. We validated this quantitatively by k-nearest-neighbors (KNN) classification (k=5) directly on the embeddings, which correctly assigned all seven tested unseen alleles to their respective supertypes without additional training (Supplementary Fig. 2a). To test whether the embeddings also reconstruct functional binding motifs, we examined alleles that are not present in training, including HLA-A*02:52, B*67:01, and B*81:01, and found that EPIC reproduced their canonical anchor preferences, matching experimental motifs from the MHC Motif Atlas^52^ (Supplementary Fig. 2b). The embedding space thus encodes the biochemical determinants of supertype identity well enough to infer binding for novel or rare alleles.

The embedding topology also placed some alleles from distinct supertypes near one another. To characterize this systematically, we computed pairwise correlations of amino acid frequency profiles across binding peptides for all allele pairs, following the approach of Sarkizova et al.^53^, and benchmarked EPIC against their experimental immunopeptidomics data (Fig. 2d-e). The literature correlation map (Fig. 2d) exhibits the expected block-diagonal structure in which each supertype forms a compact, high-correlation cluster, and EPIC’s predictions on the same human peptide space (Fig. 2e) closely recapitulate this structure, confirming that the model has implicitly reconstructed the experimentally observed network of cross-allelic motif similarities without explicit supervision on such a task. Both maps also reveal a subset of allele pairs with high pairwise correlation despite belonging to distinct supertypes, indicating that the embedding space encodes cross-supertype submotif patterns. Pairs such as A*02:04 & B*08:01, A*30:02 & B*15:01, and A*29:02 & B*15:02 stand out as cross-supertype exceptions (Fig. 2d-e). Sequence logo analysis of peptides shared between each pair revealed the molecular basis of these relationships: each pair converges on shared anchor chemistry (Fig. 2f-g). A*02:04 and B*08:01 share a leucine anchor at P2 and P9; A*30:02 and B*15:01 share a dominant tyrosine anchor at P9; and A*29:02 & B*15:02 both have a tyrosine/phenylalanine at P9. EPIC’s predicted logos match the literature logos with high fidelity across all three pairs, reproducing both the convergent submotif signatures and the allele-specific secondary preferences (Fig. 2f-g). Together, these results establish that EPIC’s HLA embedding space encodes binding-pocket chemistry at two levels: supertype organization that supports zero-shot generalization to unseen alleles, and cross-supertype submotif relationships reflecting shared anchor chemistry between otherwise divergent alleles.

### Proteome-wide discovery of HLA-broadly presented HIV epitopes with population-scale coverage

A critical challenge in vaccine development for evolving and diverse viruses such as HIV is identifying epitopes that are simultaneously presented across diverse HLA alleles to provide broad population coverage, and that are conserved across circulating viral strains to remain effective despite viral evolution^54–56^. We therefore used EPIC to identify HIV epitopes that are both presented broadly across HLA alleles and conserved across viral strains, the two properties a population-spanning vaccine must satisfy. We first confirmed that EPIC’s cross-allelic predictions extend from the human immunopeptidome to a combined HIV proteome consisting of canonical proteomes of 10 HIV-1:M strains. Despite the substantial sequence divergence between human and HIV proteins, the combined HIV proteome correlation map preserved the same block-diagonal supertype structure, and the same cross-supertype exceptions (e.g., A*29:02 & B*15:02, A*23:01 & C*14:02, C*15:02 & B*15:17) emerged independently, with their shared P2/P9 submotifs faithfully reproduced (Supplementary Fig. 2c-d). These biochemical signatures therefore operate consistently across species.

We then applied EPIC to a proteome-wide screening for HLA-broadly presented HIV-1:M epitopes (Fig. 3a). Reference proteomes of the 10 HIV-1:M strains were scanned with a 9-mer sliding window, generating 17,495 unique candidate peptides, each scored against all 795 HLA allele embeddings in a single batched operation (1.39×10⁷ peptide–HLA pairs). Peptides were ranked by the number of alleles exceeding a stringent presentation threshold (top 0.5 percentile), yielding a prioritized set of broadly presented candidates. Most cross-allelic presentation was restricted within supertypes, as expected (Fig. 3b). The canonical epitope SLYNTVATL (SL9), for instance, was correctly predicted to be broadly presented across 69 HLA-A*02 alleles, consistent with extensive patient studies^57,58^; EPIC additionally predicted cross-supertype presentation by HLA-A*74:04 (A03), B*15:58 (B62), and B*48:05 (B27), suggesting routes to expand coverage (Supplementary Table 1). Beyond SL9, EPIC identified 20 top cross-allelic candidates, 18 of which were reported in the Los Alamos National Laboratory (LANL) HIV Immunology Database, matching the database’s recorded alleles while additionally nominating previously unrecorded ones (Supplementary Table 1). Assessing conservation across HIV-1 subtypes, several candidates including FPISPIETV, AVFIHNFKR, and FSPEVIPMF were highly conserved across all selected subtypes, making them attractive universal vaccine targets (Fig. 3b).

**Figure 3.**
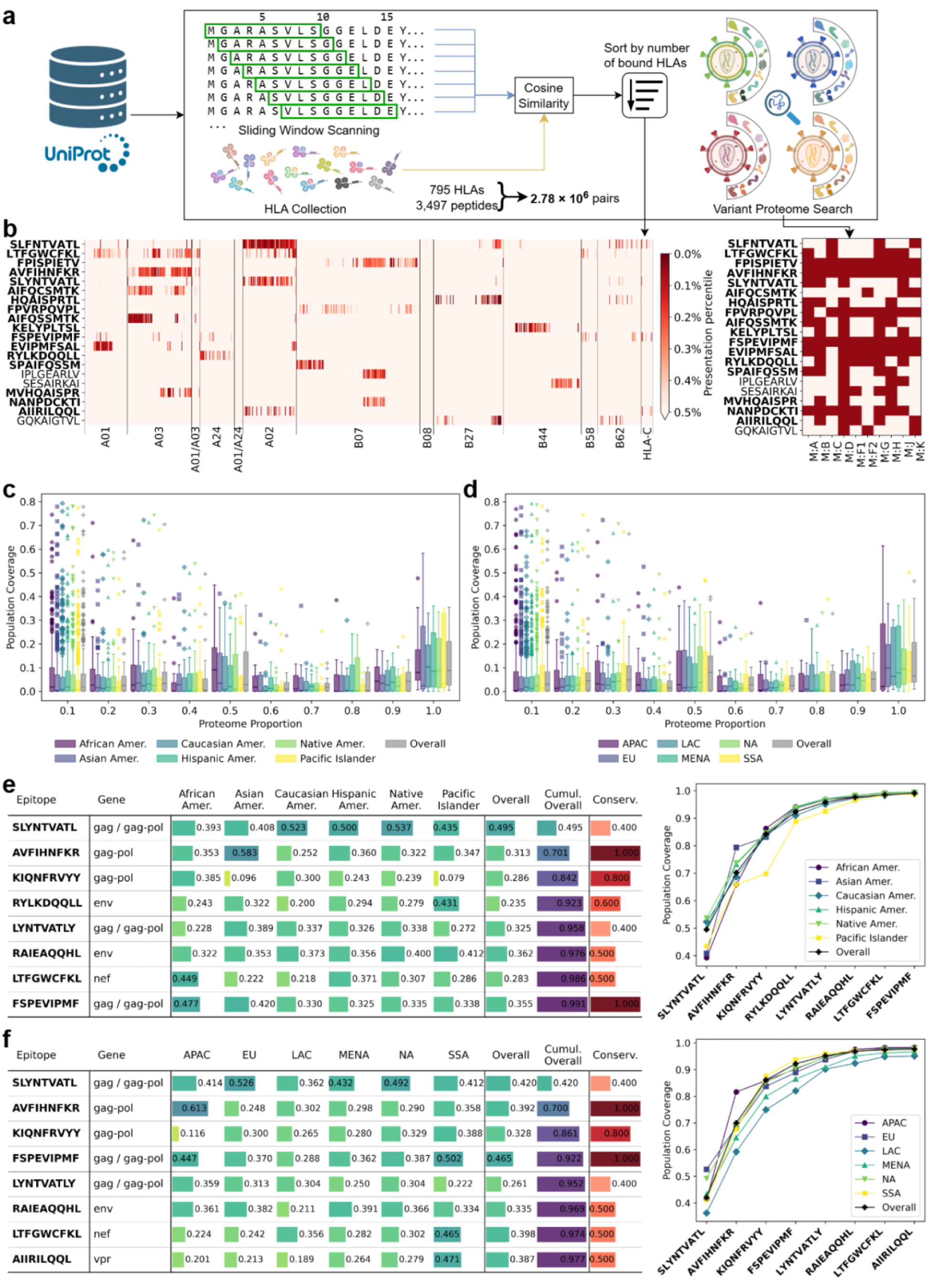
a, Workflow schematic of the cross-allele viral epitope discovery pipeline. b, Top 20 predicted cross-allele peptides from multiple HIV-1 group M proteomes, ranked by the number of predicted presenting alleles. Only peptides that appear in the proteomes of at least 3 HIV variants are reported. Epitopes reported in the LANL database are bolded. c-d, Coverage versus conservation tradeoff for the US (e) and global (f) population. e, An optimal epitope cocktail set selected to maximize US population coverage. All epitopes appear in the proteome of subtype B, the dominant strain in the US. Individual epitope information is listed in the table (left). Cumulative coverage for each racial group and for the overall US population is plotted (right). f, An optimal epitope cocktail selected to maximize global population coverage. All epitopes appear in the proteome of subtype C, the dominant strain globally. Abbreviations: Amer: American; Cumul: Cumulative; Conserv: Conservation; APAC: Asia and the Pacific; EU: Europe; LAC: Latin America and the Caribbean; MENA: Middle East and North Africa; NA: North America; SSA: Sub-Sahara Africa.

Next, we ranked pan-allelic HIV epitopes by the number of presenting HLA alleles. Interestingly, allele count proved a poor proxy for overall population coverage as it weights all alleles equally, whereas coverage depends on the population-specific allele and genotype frequencies. Thus, an epitope that is bound to many rare alleles only reaches a small proportion of the population, and an epitope that offers high coverage for one population may provide poor protection for another^59–61^. Among the top 10 epitopes ranked by allele count, overall US population coverage varied widely from 0.744 down to 0.176 with four covering less than a third of the population despite their high allele counts (Supplementary Fig. 3). This disconnect motivates a population-aware analysis. Stratifying coverage by ethnic group further revealed that some of the epitopes with low overall population coverage nonetheless provide substantial, clinically meaningful coverage in specific populations, candidates that neither allele-count nor overall-coverage ranking would surface. LTFGWCFKL, for example, covers 44.9% of African Americans, more than twice its 21.8% coverage of Caucasian Americans (overall 28.3%), a consequential skew given that Black/African American individuals bear a disproportionate share of the US HIV burden^62,63^. Similarly, AVFIHNFKR covers 58.3% of Asian Americans versus 25.2% of Caucasian Americans (overall 31.3%). These population-specific candidates directly address the coverage disparities that motivate equitable vaccine design.

Across all screened epitopes, the relationship between population coverage and viral conservation is summarized in boxplots for US populations (Fig. 3c) and global regions (Fig. 3d). The distribution skews toward lower conservation, reflecting the sequence variability of most HIV genomic regions. Among lowly conserved epitopes (conservation ≤ 10%), a small subset reaches high population coverage (> 50%) by targeting alleles common across multiple groups, but at the cost of durability against diverse strains; at high conservation (≥ 90%), far fewer epitopes achieve high population coverage, with AVFIHNFKR a notable exception (> 58% Asian American coverage). Cumulative coverage curves show that a cocktail of 8 complementary, population-targeted epitopes balancing conservation and coverage can collectively exceed 99.1% cumulative coverage across all US ethnic groups and 97.7% for global regions (Fig. 3e-f). Together, these analyses reveal that effective and equitable HIV vaccine design requires explicit optimization of conservation and population-stratified coverage, a multi-objective prioritization now enabled by EPIC’s proteome-scale screening and population-scale HLA evaluation.

### Ultrafast population-scale tumor neoantigen discovery across millions of somatic mutations

Next, we applied EPIC to tumor neoantigen discovery, addressing a challenge distinct from pathogen vaccine design. Tumor neoantigens arise from nonsynonymous somatic mutations, of which only a small fraction produces peptides that are both presented on MHC molecules and recognized by the T-cells^5,7^. MHC presentation therefore constitutes a necessary first filter for T-cell recognition: a mutation that alters whether a peptide is displayed defines which neoantigens are even available for T cell surveillance^64^, and mutations that create or substantially enhance presentation are of particular interest^65–68^. Systematically mapping these mutation-induced presentation changes at population scale involves screening millions of tumor mutations against hundreds of diverse HLA alleles and requires computing billions of peptide–HLA combinations, which remained computationally prohibitive with existing tools.

We applied EPIC to 3.6×10^6^ missense somatic mutations curated from the Catalogue of Somatic Mutations in Cancer (COSMIC) database (Fig. 4a, Supplementary Fig. 4). For each mutation, we generated all 9-mer peptides spanning the variant site (up to 9 peptides per mutation, depending on protein context) and computed presentation rankings for both mutant and wild-type sequences across all 795 HLA alleles. This workflow quantifies presentation gain (mutations creating novel presentation) or loss (mutations disrupting existing presentation) at each peptide position, providing a systematic map of how tumor evolution reshapes the antigenic landscape. Computational efficiency enabled by EPIC’s architecture proved essential. EPIC completed the entire scan—approximately 5×10¹⁰ peptide–HLA combinations—in 3.9 hours on a single GPU (Fig. 4b). By comparison, NetMHCpan 4.1 would require an estimated 6.9 years using the same hardware, and other predictors would need 28.6 days (MHCflurry 2.0), 7.9 days (MixMHCpred 3.0), 8.9 months (Anthem), 5.7 years (TransPHLA), and 2.2 years (MHCSeqNet2). This reduction from years to hours makes systematic, patient-scale neoantigen analysis practical within clinically relevant timeframes.

**Figure 4.**
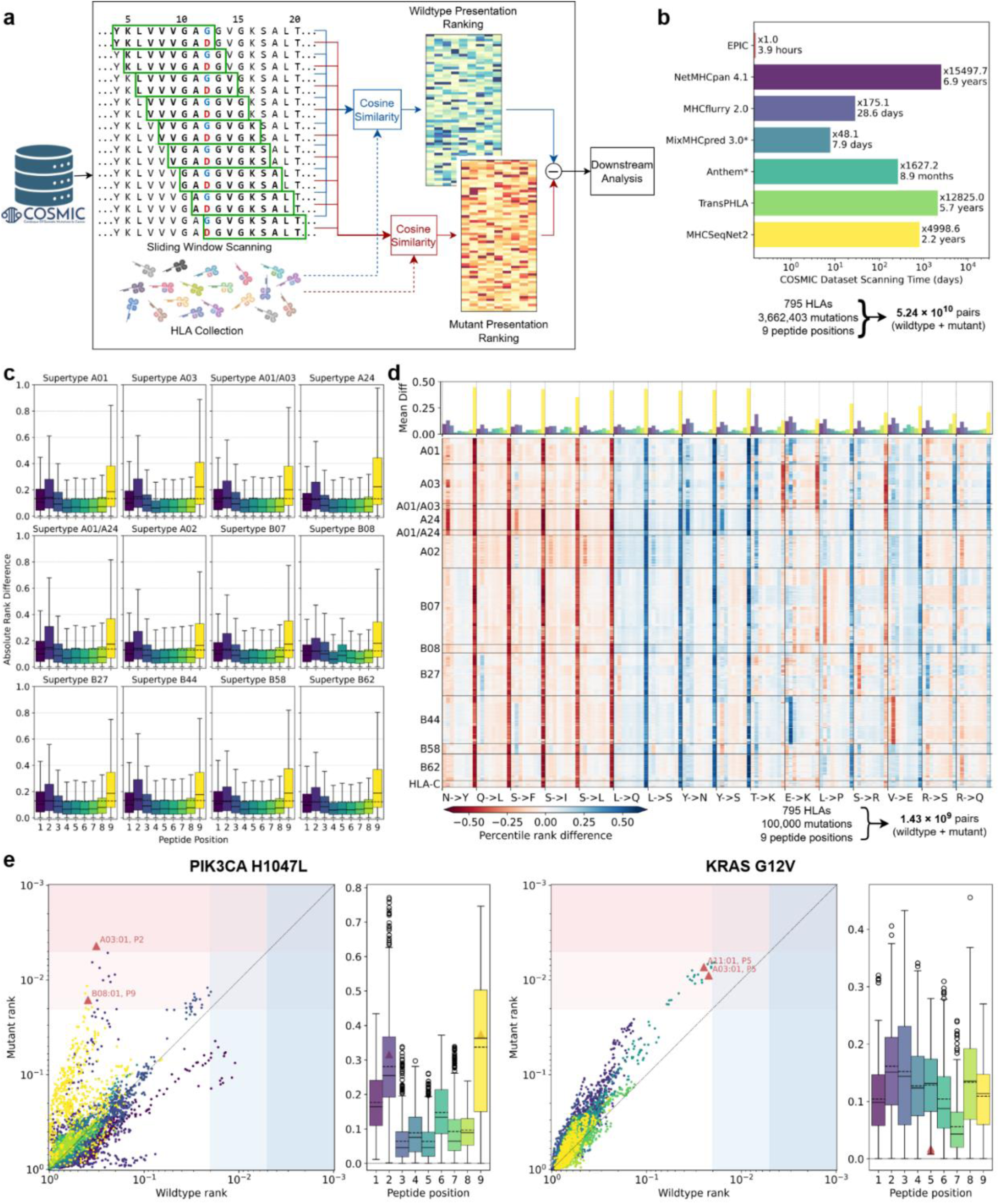
EPIC discovers effects of missense mutations on peptide presentation by analyzing a large dataset of human somatic missense mutations from COSMIC. a, Workflow schematic of the neoepitope scanning pipeline. b, Inference time for scanning the complete dataset of missense mutations from COSMIC. Models marked by asterisks (MixMHCpred 3.0^47^ and Anthem^48^) are not deep learning models. c, Average absolute magnitude of presentation-ranking shift caused by missense mutations at each peptide position for common HLA-A and -B supertypes. d, Effects of selected mutations on peptide presentation rankings. Heatmap (bottom) shows the magnitude of change in presentation ranking against each HLA allele, while barplot (top) shows its average across HLA alleles. e, Predicted mutant versus wildtype presentation rankings for two example mutations, namely PIK3CA H1047L (left) and KRAS G12V (right). Scatterplot shows presentation rankings for that mutation at each peptide position against each HLA allele, colored by peptide position. Dots above the diagonal line represent gain of presentation while those below represent loss of presentation. The region corresponding to presentation of wildtype peptides at 2% and 0.5% thresholds is colored in two shades of blue, while that corresponding to mutant peptides is colored red. Boxplot shows the magnitude of change in presentation ranking averaged across HLA alleles at each peptide position. HLA-mutant pairs reported in the literature are marked with red triangles.

The analysis revealed interpretable positional patterns of mutation-induced presentation change. We quantified the magnitude of presentation-ranking shifts caused by missense mutations at each peptide position across common HLA supertypes (Fig. 4c). Position 9 (P9) exhibited the largest shifts regardless of supertype, followed by position 2 (P2) with moderate effects, while other positions showed minimal sensitivity. This ordering is consistent with P2 and P9 serving as the primary MHC anchor positions^52^. To examine substitution effects directly, we analyzed how specific amino acid changes affect presentation across all 795 HLA alleles (Fig. 4d). Mutations replacing proline, glutamine, glycine, asparagine, or serine with hydrophobic residues (leucine, isoleucine, tyrosine, phenylalanine, valine) consistently caused dramatic presentation gains at P9 and sometimes P2 across most alleles regardless of supertype, while the reverse substitutions caused widespread losses. This analysis also revealed that the same substitution can act differently depending on its peptide position and allele supertype. An E to K mutation, for example, drove gain of presentation across most A03 alleles when occurring at P9, yet caused loss of presentation for B44 supertype alleles when occurring at P2. Similarly, a V to E mutation caused gain of presentation at P2 but moderate loss at P9 across the same B44 supertype (Fig. 4d).

To demonstrate EPIC’s utility for prioritizing clinically relevant neoantigens, we analyzed presentation changes for well-characterized oncogenic driver mutations (Fig. 4e). The PIK3CA H1047L mutation, one of the most frequent alterations in breast and other solid tumors^69,70^, showed dramatic presentation gain when the mutation occurred at P2 for A*03:01, with mutant leucine replacing wild-type histidine. This matches experimental findings: the PIK3CA H1047L neoantigen restricted by A*03:01 is immunogenic, elicits robust T cell responses in tumor-bearing patients, potentially serving as a target for adoptive T cell therapy^71,72^. Beyond the validated A*03:01 restriction, EPIC identified additional A03-supertype alleles with similar presentation-gain patterns such as A*03:04, A*03:05, A*03:16, A*30:08, A*68:10, A*68:14, and A*74:05, nominating additional HLA genotypes for experimental validation and allele-specific TCR discovery (Supplementary Table 2). In contrast, the KRAS G12V mutation showed minimal presentation change across all 795 HLA alleles at every position (Fig. 4e), consistent with reports that KRAS G12V–reactive T cells recognize the mutant antigen mainly through changes in TCR contact residues, while differential presentation plays a smaller role^73,74^. EPIC further resolved how the same recurrent mutation can reshape presentation differently depending on its peptide register and the HLA allele involved. CSNK1A1 S27L generated strong A02-supertype binders when the mutation occupied the P2 anchor whereas at P9 the same substitution drove gain of presentation on some B*07 and B*08 alleles (Supplementary Fig. 5). EGFR L858R showed comparable register dependence: at P7 both wild-type and mutant peptides were well presented at A*03:01, while at P9 the mutation specifically created presentation for alleles such as A*31:01, A*33:03, and A*68:01 (Supplementary Fig. 5). In contrast, BRAF V600E–derived peptides were not strong binders for any of the 795 HLA alleles in any register, indicating that this pivotal oncogenic driver is unlikely to yield any presented neoantigens (Supplementary Fig. 5). Such position dependence of presentation shifts caused by mutations is consistent with previous findings in literature^68,75^, suggesting peptide register and HLA context are important determinants of neoantigen formation.

### Comprehensive human proteome cross-reactivity screening for TCR safety assessment

While identifying immunogenic tumor neoantigens is critical for precision cancer immunotherapy, translating these discoveries into effective therapies requires TCRs that can specifically and efficiently target these antigens. Naturally occurring tumor-reactive TCRs isolated from patients are highly specific as they have undergone thymic selection, which reduces cross-reactivity to healthy tissues. However, they typically exhibit insufficient binding affinity for effective therapeutic targeting due to central tolerance mechanisms that eliminate high-affinity self-reactive T cells^76–78^. To overcome this limitation, current clinical TCR-based therapies predominantly use affinity-enhanced TCRs targeting antigens such as NY-ESO-1^79^ and MAGE-A4^80^. While affinity enhancement restores efficient targeting, it simultaneously increases cross-reactivity risk with self-antigens—peptides sharing sequence similarity with the tumor epitope but presented on healthy tissues^39,81^. This risk proved fatal in an earlier clinical trial where an affinity-enhanced MAGE-A3 TCR caused cardiac toxicity through cross-recognition of a Titin epitope in heart muscle^40,82^. This clinical failure highlights the urgent need for comprehensive cross-reactivity screening against the entire human proteome before affinity-enhanced TCRs advance to clinical trials. However, comprehensive safety assessment requires evaluating over 30 million possible peptides from the human proteome against patient-specific HLA alleles, a combinatorial challenge that has remained computationally intractable with existing methods.

To address this challenge, we developed an end-to-end cross-reactivity discovery pipeline (Fig. 5a, Supplementary Fig. 6a). Given a query HLA-target pair, the full set of human peptides is first filtered by predicted presentation against the query HLA. The filtered peptides are then ranked by sequence similarity to the query target^83^ and the top candidates are retained for downstream experimental validation. To make this cross-reactivity discovery pipeline accessible to the broader research community, we developed a user-friendly web-based tool (Supplementary Fig. 6b) where users may input any epitope sequence and HLA allele to identify potential cross-reactive epitopes from the human proteome. The tool returns ranked candidates with protein and peptide annotation, presentation and similarity score, highlights peptides cataloged in the HLA Ligand Atlas^84^ as naturally presented antigens with direct links to detailed ligand information, and provides downloadable results for further analysis, enabling researchers to perform comprehensive safety assessments without requiring computational expertise or infrastructure.

**Figure 5.**
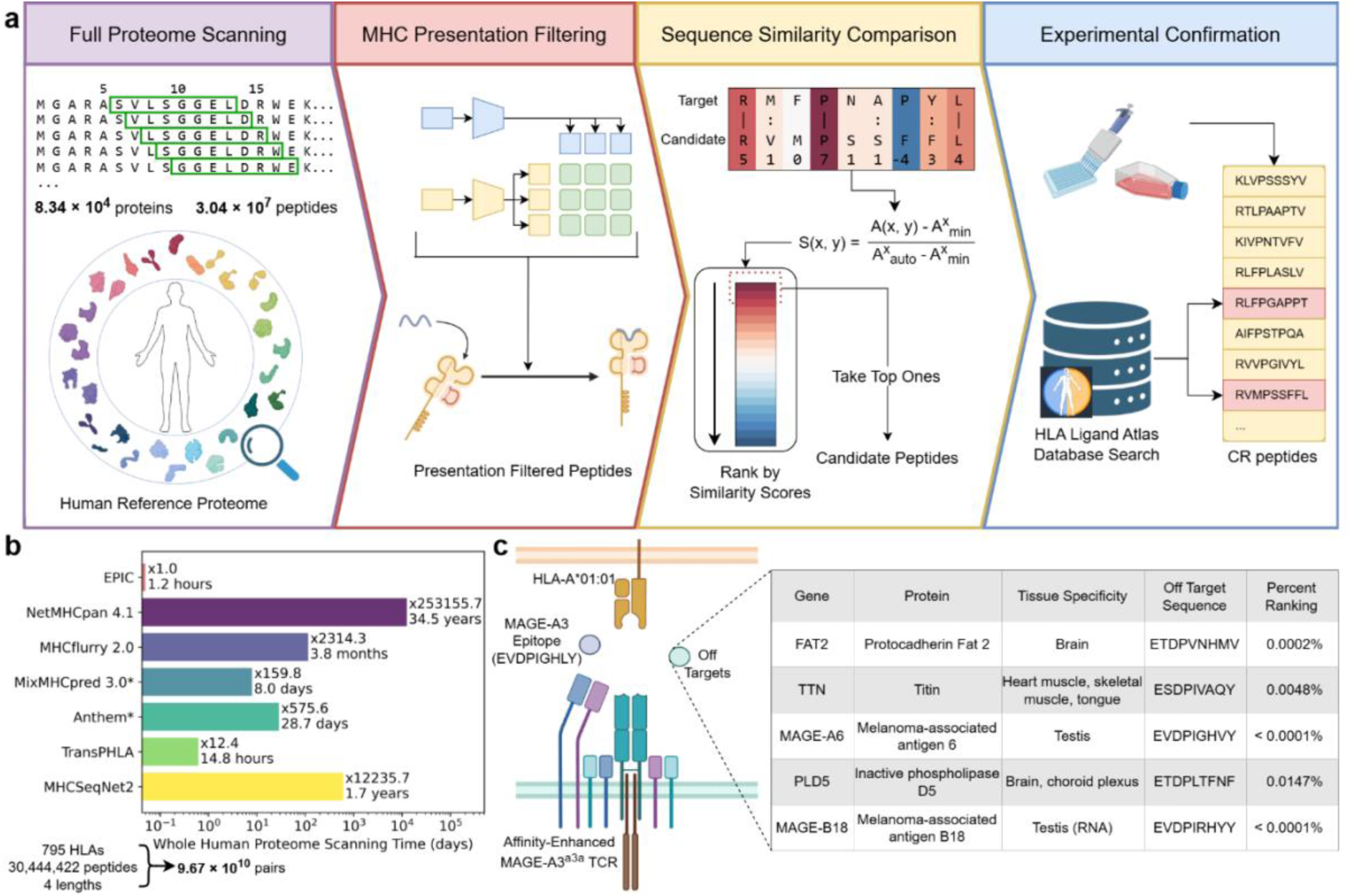
EPIC performs cross-reactivity screening on the entire human proteome. a, Workflow schematic of the cross reactivity discovery pipeline. b, Inference speed of whole human proteome scanning against one HLA allele. c, Recovery of cross-reactive peptides reported in the literature against MAGE-A3 epitope EVDPIGHLY. Percentile ranking means the ranking of the off target against the entire pool of human peptides.

EPIC demonstrated superior computational efficiency and speed advantage for proteome-scale cross-reactivity screening. Scoring all possible human peptides from 8-mers to 11-mers against 795 HLA alleles (96.7 billion peptide-HLA combinations) required only 1.2 hours on a single GPU, compared to 34.5 years for NetMHCpan 4.1 and months for other tools (Fig. 5b). We further saved the embeddings of all 795 HLA alleles and all possible peptides from the entire human reference proteome on disk so that any subsequent query requires only a fast embedding lookup and sequence similarity computation within seconds (Supplementary Fig. 6a). Beyond speed, the biological accuracy of the cross-reactivity discovery pipeline is equally critical for clinical utility. We benchmarked the pipeline against the affinity-enhanced MAGE-A3 TCR whose fatal cardiac toxicity motivates this work (Fig. 5c). The MAGE-A3 epitope, namely EVDPIGHLY, of this TCR has five well-known cross-reactivity self-antigens^85^. The pipeline successfully recovered all self-antigens from the set of over 3×10^7^ human peptides, ranking four of them within top 0.005% and the fifth one at 0.015% among all human peptides. This demonstrated that our pipeline is highly capable of accurately identifying true cross-reactivity self-antigens.

### Identification and validation of cross-reactive epitopes for AI-designed pMHC binders targeting tumor antigens

Having validated EPIC on known clinical cases, we next applied the pipeline for identifying novel off-target risks in AI-designed pMHC binders, a more stringent test requiring generalization to previously uncharacterized cross-reactivity patterns. Naturally occurring tumor neoantigen-reactive TCRs are extremely rare and difficult to identify, prompting recent advances in AI-based protein design that enable de novo generation of synthetic minibinders targeting any specified peptide-MHC complex^86–88^. These AI-designed pMHC binders provide a powerful solution to TCR scarcity, yet they introduce a critical safety challenge: unlike naturally occurring TCRs who undergo thymic selection to eliminate self-reactive clones, synthetic binders bypass evolutionary selection entirely and may therefore engage self-antigens presented on healthy tissues. Because a synthetic binder is engineered against the surface of a specific target pMHC complex, off-target recognition is most likely to arise from human peptides that both are presented by the target HLA and resemble the target epitope in sequence, which can reconstitute a sufficiently similar pMHC surface for the binder to engage. We therefore used EPIC to screen the human proteome in two steps: first filtering for peptides predicted to be presented by the target HLA, then ranking the presented ones by sequence similarity to the target epitope, nominating the candidates most likely to constitute genuine cross-reactive off-targets for the AI-designed binder.

To identify cross-reactive targets for AI-designed pMHC binders, we applied EPIC’s cross-reactivity prediction pipeline to two independently designed synthetic minibinders targeting HLA-A02:01-restricted tumor antigens: WT1 (RMFPNAPYL), which is overexpressed in hematologic malignancies and solid tumors^89,90^, and MART1 (ELAGIGILTV), which is overexpressed in melanoma^19,91^. EPIC screened all 30.4 million human proteome 9-mers through sequential presentation filtering and sequence similarity ranking, identifying the top 915 and 772 unique cross-reactivity candidates for WT1 and MART1, respectively. To validate these predictions under biologically relevant conditions, we leveraged the SABR (Signaling and Antigen-presenting Bifunctional Receptors) platform, a pooled T cell activation assay to determine cross-reactivity, which has proven highly sensitive for detecting physiological TCR-pMHC interactions through CAR-mediated signaling^92^. Each candidate peptide was engineered as a single-chain pMHC trimer (peptide-HLA-A*02:01-β2m)^93^ fused to a cytoplasmic CAR signaling domain (CD28-CD3ζ). DNA oligos encoding pooled peptides were synthesized and cloned into the pMHC-CAR construct, and expressed in Jurkat NFAT-GFP reporter T cells via low multiplicity-of-infection lentiviral transduction to ensure each cell expresses a single unique candidate pMHC. We generated a library of Jurkat reporter T cells with diverse cross-reactive pMHC-CAR with balanced distribution (Supplementary Fig. 7a). In parallel, we fused each pMHC binder to a complementary CAR signaling domain (4-1BB-CD3ζ) and stably expressed it in separate Jurkat T cells. When binder-expressing Jurkats are cocultured with the pMHC-CAR reporter T cell library, specific binding events trigger intracellular signaling that activates the NFAT pathway and drives GFP expression. Flow cytometry isolation of GFP-positive cells followed by deep sequencing of integrated pMHC sequences enables high-throughput identification of functionally cross-reactive epitopes under physiological signaling conditions (Fig. 6a).

**Figure 6.**
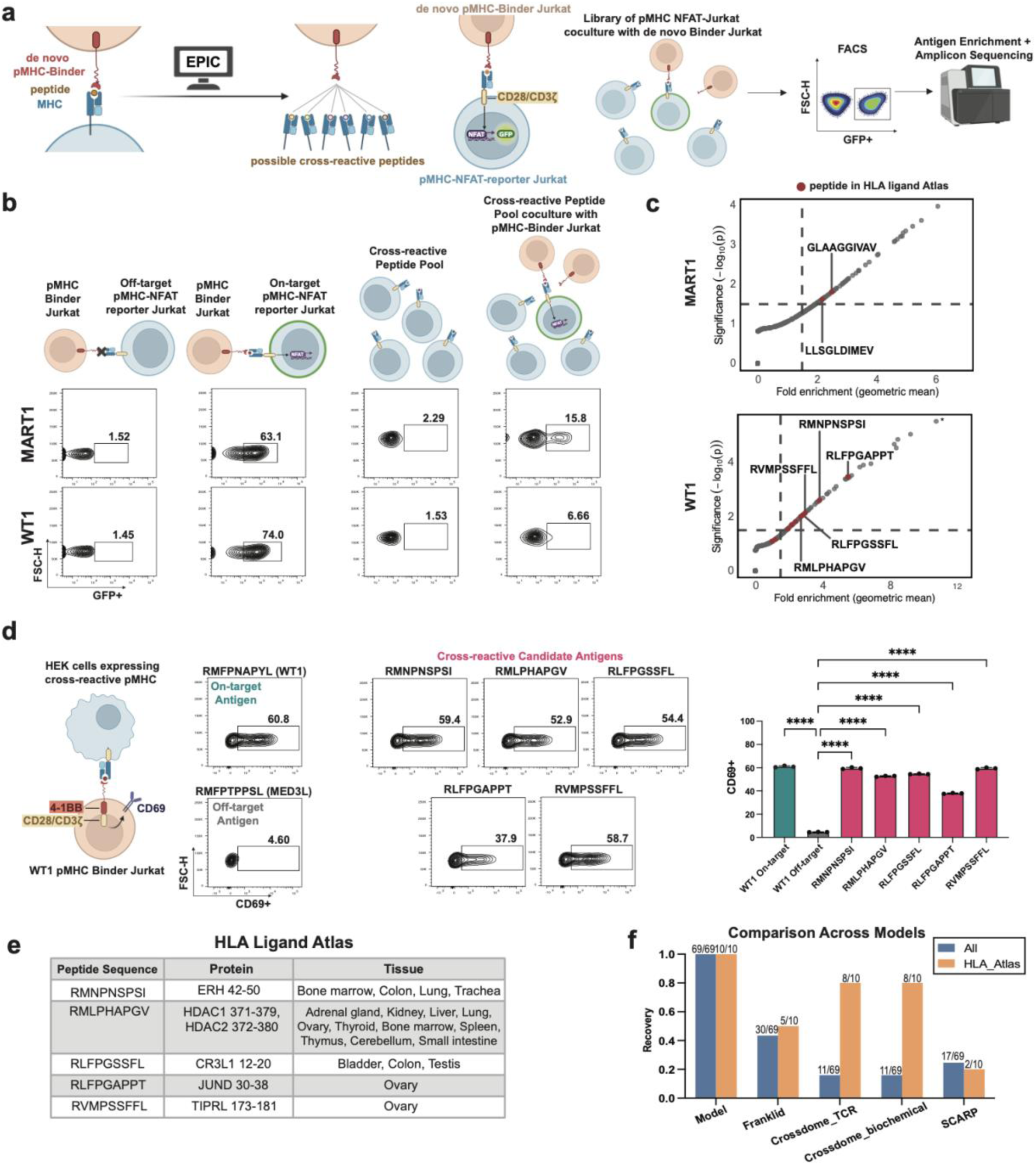
Cross-reactivity screen of AI-designed pMHC binders. a, Schematic of the screening strategy used to identify in silico–predicted cross-reactive peptides recognized by de novo pMHC binders. A library of NFAT reporter Jurkat cells expressing predicted peptide–MHC complexes was cocultured with Jurkat cells expressing the corresponding de novo pMHC binder. Engagement of cognate or cross-reactive pMHC ligands induced NFAT-driven GFP expression in reporter cells, enabling enrichment and identification of candidate peptides by fluorescence-activated cell sorting (FACS) and next-generation sequencing. b, Quality control of binder specificity and functionality. Binder-expressing Jurkat cells showed robust NFAT-GFP activation in response to cognate pMHCs (MART1 or WT1), minimal activation with off-target controls, and increased activation when cocultured with a pooled library of 1,000 predicted cross-reactive peptides, indicating the presence of functional cross-reactivity within the pool. c, Enrichment analysis of peptides extracted from sorted reporter cells, shown as the geometric mean fold enrichment of each peptide relative to the input library peptide pool. Peptides highlighted in red are annotated in the HLA Ligand Atlas. d, Functional validation of the 5 candidate cross-reactive peptides. Jurkat cells expressing the WT1 pMHC binder were cocultured with HEK cells expressing individual cross-reactive peptide–MHC complexes, and activation was assessed by CD69 upregulation driven by the 4-1BB and CD28 costimulatory domains. e, Table summarizing five biologically relevant cross-reactive peptides identified in the screen against WT1 pMHC binder, including peptide sequence, source protein, and tissue expression in healthy donors. All annotations are derived from the HLA Ligand Atlas. f, The WT1 experiment identified 69 cross-reactive peptides, including 10 annotated in the HLA Ligand Atlas.

We first validated pMHC binder specificity and signaling competence using defined controls (Fig. 6b). Cognate pMHC stimulation elicited robust NFAT-GFP activation (63.6% and 74.5% GFP-positive for MART1 and WT1 binders, respectively), while off-target controls produced minimal activation (<2%), confirming high specificity. When Jurkat reporter T cells expressing the library of EPIC-predicted cross-reactive pMHC were cocultured with binder-expressing T cells, we observed reproducible increases in NFAT-GFP signal (15-22% GFP-positive) compared to reporter T cells alone (2-3%), indicating functional cross-reactive antigens within the predicted pools (Fig 6b). To identify specific cross-reactive antigens, we sorted GFP-positive cells and performed deep sequencing of pMHC constructs to quantify enrichment (Fig 6c). For MART1, we identified 78 cross-reactive peptides exceeding significance thresholds (log2 fold-change >1.5, adjusted p < 0.05), with the top peptide showing ∼6-fold enrichment. Similarly, the WT1 binder yielded 69 cross-reactive peptides, with the top peptide exhibiting ∼9-fold enrichment and 10 of the 69 WT1 peptides (14%) appeared in the HLA Ligand Atlas, providing independent validation of natural presentation.

To rigorously validate these results, we selected the 5 top-enriched WT1 peptides that are also in the HLA Ligand Atlas and tested them individually using an orthogonal CD69-based T-cell activation assay (Fig. 6d). HEK293T cells expressing individual single-chain pMHC constructs for each candidate were cocultured with binder-CAR Jurkats T cells, with binding inducing T cell activation maker CD69 expression quantified by flow cytometry. All five peptides triggered statistically significant CD69 upregulation (35-60% positive) compared to off-target controls (4.6%, P < 0.0001), with some approaching the cognate WT1 response (∼60%). These high activation levels raise safety concerns, as cross-reactive epitopes triggering activation could cause substantial on-target, off-tumor toxicity^40^. Analysis of protein sources revealed that all five validated cross-reactive peptides are naturally presented across diverse healthy tissues (Fig. 6e). For example, an HDAC1/2-derived peptide was detected in HLA-A*02:01 immunopeptidomes from 11 healthy tissues including kidney, liver, lung, spleen, cerebellum, small intestine, etc. The remaining peptides showed various tissue distribution, including vital organs where immune damage could cause life-threatening complications.

Finally, we leveraged experimentally validated dataset as a benchmark to evaluate the performance of existing cross-reactivity prediction methods (Fig. 6f). EPIC achieved 100% recall as expected, while published pipelines showed substantially lower recovery: 15.9-43.5% of all validated epitopes and 20-80% even when restricted to the 10 HLA Ligand Atlas-confirmed naturally presented peptides (sCRAP^94^ 20%, Frankild^83^ 50%, CrossDome^95^ 80% for both modes). To understand this performance gap, we performed motif analysis on the experimentally validated peptides and cross-reactive candidates predicted by multiple models through UMAP clustering. Clusters containing validated cross-reactivities (conveniently called CR clusters) exhibited both canonical HLA-A*02:01 anchor residues (leucine/methionine at P2, leucine/valine at P9) and the P4/P7 proline pattern for binder recognition (Supplementary Fig. 7b). Other clusters (non-CR clusters) captured the P4/P7 signature but lacked presentation-compatible anchors, biological false positives that mimic binder contacts but cannot be displayed by HLA-A*02:01.

Sequence-only methods, namely Frankild and CrossDome, placed 63.9-84.1% of predictions in non-CR clusters, while EPIC achieved 99.1% in CR clusters, demonstrating superior integration of dual constraints: MHC presentation compatibility and binder contact mimicry. In addition, we also analyzed embedding space organization of EPIC, native ESM-2, and sequence-based BLOSUM62 (Supplementary Fig. 7c). UMAP visualization revealed that EPIC’s learned representation cleanly separates presentation-compatible cross-reactivities (orange cluster) from random human peptides (blue) and artificial negatives engineered with high WT1 epitope sequence similarity but lacking HLA-A*02:01 anchors (green) (Supplementary Fig. 7c). In contrast, ESM-2 and BLOSUM62 embeddings extensively intermixed these categories, demonstrating that EPIC’s contrastive finetuning encodes presentation-relevant constraints absent from general protein models. Together, EPIC enables rapid and comprehensive pre-clinical safety assessment for both TCR therapies and AI-designed pMHC binders, potentially preventing fatal toxicities and accelerating safe clinical translation of affinity-enhanced T cell therapy.

## Discussion

Current pMHC presentation predictors such as NetMHCpan^25^, MHCflurry^21^, and TransPHLA^22^ require one complete pass of the model for each peptide-MHC pair, as they either concatenate the two molecules into one input string, or merge their intermediate embeddings inside the model. Thus, the computation cost grows with the product of the number of peptides and alleles. It is therefore challenging to achieve proteome-scale screening across population-scale HLA diversity with existing tools. EPIC reframes peptide–MHC-I presentation prediction as reusable representation learning rather than repeated pairwise sequence encoding. By independently encoding each unique peptide and HLA sequence and reusing these representations across comparisons, EPIC replaces repeated neural-network evaluation with scalable similarity-based scoring. This substantially reduces the dominant computational cost of pMHC presentation prediction– generating sequence embeddings–while retaining strong predictive performance, enabling proteome- and population-scale analyses within clinically relevant timeframe. Contrastive learning organizes experimentally observed peptide–HLA pairs within a shared representation space whose HLA geometry recapitulates established supertypes, canonical binding motifs and cross-supertype motif relationships. This formulation links computational scalability with information sharing across HLA diversity, enabling analyses of viral proteomes, somatic mutations and therapeutic off-target candidates within a single framework. Contrastive learning has been applied to modeling of TCR-pMHC binding^96–98^, TCR sequence encoding^99–101^, and optimization of pMHC binding prediction models^24,102,103^ before. However, this technique has never been used to directly predict peptide presentation by MHC-I. With EPIC, we demonstrated for the first time that, beyond serving as an optimization technique, contrastive learning could be directly applied in such predictions with state-of-the-art performance and high computational efficiency.

For pathogen vaccine design, EPIC’s population-scale screening reframes how broadly presented epitopes should be prioritized. Ranking candidates by the number of presenting HLA alleles proved to be a poor proxy for real-world impact as an epitope binding many rare alleles may reach a small proportion of the population. Explicitly optimizing population-stratified coverage uncovers epitopes matched to the groups that most need them, directly addressing the access disparities that pervade current immunotherapy^35,104^. Importantly, this purely computational coverage–conservation optimization converged on epitopes with established protective relevance: 5 of the 8 epitopes in the optimal US coverage set (AVFIHNFKR, RAIEAQQHL, LYNTVATLY, LTFGWCFKL, and FSPEVIPMF) are previously reported to elicit strong CD8+ T cell responses with proliferative, stem-like phenotypes in HIV elite controllers and/or post-treatment controllers in the US^105^. EPIC recovers these clinically validated epitopes without any input from immunogenicity or clinical-outcome data, providing orthogonal evidence that the screening potentially identifies biologically meaningful targets. Among them, FSPEVIPMF is particularly compelling as a universal vaccine candidate. It combines 100% conservation across HIV-1:M lineages with balanced population coverage that modestly favors African Americans (47.7% vs. 33% for Caucasian Americans), the group bearing the greatest HIV burden in the US^62,63^. Together, these findings reinforce our central argument that effective, equitable vaccine design must jointly optimize viral conservation and population-stratified coverage.

For tumor neoantigen discovery, EPIC’s throughput enables HLA-genotype-based patient stratification. For PIK3CA H1047L, EPIC recovered the validated A*03:01 restriction and nominated a family of additional A03 alleles predicted to present the same epitope, mapping the broader genotype space of patients who might benefit from a shared-neoantigen therapy and directly informing trial eligibility and off-the-shelf design^71^. Mutation-derived neoantigens may have inherently narrow reach. In melanoma and non-small cell lung cancer, the highest-mutational-burden tumors, only ∼1% of identified tumor antigens derive from mutated sequences, with ∼99% arising from unmutated genomic sources, largely because most mutations are poorly expressed or fall outside regions proficient for MHC-I peptide generation^106^. Because EPIC scores arbitrary sequence at proteome scale, the same framework extends to these far larger, often patient-shared sources including gene fusions, cancer-testis antigens, cryptic peptides from non-canonical open reading frames and endogenous retroviral elements, which can be both shared and immunogenic owing to cancer-restricted expression^107–110^. These antigens broaden potential population coverage, though self-derived antigens among them may carry greater on-target, off-tumor risk^111^.

The neoantigen analysis also revealed that EPIC recapitulates processing-related patterns despite training only on presentation data. Mutation sensitivity was largest at P9, intermediate at P2, and minimal at P1. While P2 and P9 are the canonical anchors, the disproportionate P9 effect aligns with its additional role in proteasomal cleavage. The C-terminus of MHC-I ligands is the cleavage site, and the proteasome’s chymotrypsin-like activity favors hydrophobic residues while disfavoring proline and glycine, and the low P1 sensitivity mirrors post-cleavage N-terminal trimming^112–114^. Substitution effects reinforced this observation. Introducing hydrophobic residues at P9 produced presentation gains and the reverse caused losses, the directionality expected from cleavage preferences. We interpret this cautiously. EPIC does not explicitly model cleavage, transport, or expression. Because the training immunopeptidome is itself the end product of the processing pathway, the model appears to absorb cleavage-consistent signal from presented-peptide composition as seen in prior predictors trained on MHC-I ligands that recover proteasomal preferences such as proline depletion from sequence alone^21,115^. Immunopeptidome-trained representations thus encode more of the processing pathway than their objective targets, though disentangling processing signal from binding determinants remains challenging.

Cross-reactivity screening is urgently needed to address the therapeutic safety for affinity-enhanced TCRs and recent AI-designed pMHC binders^88^. EPIC’s pipeline meets this need through a deliberate design choice: candidates are nominated by presentation against the target HLA combined with sequence similarity to the target epitope, without conditioning on TCR or binder contact residues. Receptor-aware methods such as CrossDome^95^ and sCRAP^94^ can add contact-position weighting, but this ties the candidate set to a single receptor. Our target-defined, binder-agnostic formulation yields one cross-reactivity pool per tumor antigen, independent of which TCR or synthetic binder is ultimately tested on that antigen. The practical payoff is reusability at experimental screens. Once a cross-reactive candidate reporter cell line library is built for a given target, it can screen any number of TCRs or de novo binders against that antigen, amortizing library construction and standardizing safety evaluation against a common reference, while position-specific weights can still be added where a receptor’s contact residues are known. Finally, because EPIC evaluates cross-reactivity directly through HLA presentation and sequence similarity, the same target-defined screen extends beyond therapeutic safety. Its proteome- and population-scale speed makes it feasible to screen viral, bacterial, fungal, and microbiome proteomes against the human proteome to nominate HLA-presented epitopes shared between foreign and self, especially the molecular-mimicry events that are increasingly implicated in autoimmunity^116,117^. Thus, EPIC offers a systematic and population-aware complement to experimental approaches for anticipating cross-reactivity-driven autoimmune risk.

Several limitations still remain. EPIC predicts antigen presentation, which is necessary but not sufficient for immunogenicity^118,119^. Predicted presentation also requires experimental confirmation, and recently developed high-throughput platforms such as Escape-seq or EpiScan can now provide at the scale EPIC generates candidates^120,121^. Because EPIC is trained on mass spectrometry–derived immunopeptidomes, it may inherit their detection biases, including the known underrepresentation of cysteine-containing ligands^121^. The model is currently trained by MHC class I data; extending the same decoupled, contrastive framework to MHC class II is a natural next step given its role in CD4+ T helper responses and vaccine design^122^. EPIC also does not explicitly model upstream processing such as proteasomal cleavage and transport though it appears to capture cleavage-consistent signals implicitly. Finally, our cross-reactivity pipeline ranks candidates by sequence similarity; incorporating structural similarity in future work would better capture the conformational basis of TCR and binder cross-reactivity^123^.

## Data Availability

The NGS sequencing data will be deposited to GEO database.

## Code Availability

The open-source Python code will be deposited to Github. The web-based cross-reactivity discovery tool is available at https://epic-mhc.com/ (login username: epic, password: uscepicmhc2026!).

## Acknowledgement

We thank members of Liu lab and Yu lab for discussion. This work was supported by Ming Hsieh Institute Research Award (R.L. and B.Y.), Parker Institute for Cancer Immunotherapy (B.Y.), the V foundation (B.Y.), the Pew-Stewart Scholars for Cancer Research Award (B.Y.), Margaret E. Early Medical Research Trust (B.Y.), and Scleroderma Research Foundation (B.Y.)

## Author Contributions

B.Z., B.Y. and R.L. conceived the idea. B.Z. established the pipeline. N.Y. and S.W. performed cross-reactivity screen. B.Z., N.Y., and S.W. analyzed the data. B.Z., J.W.C. and D.K. contributed to tool implementation and website construction. B.L. and D.B. contributed to AI-designed pMHC binders. B.Z., N.Y., J.W.C., B.Y., and R.L. wrote the manuscript with input from co-authors. R.L. and B.Y. supervised the project.

## Methods

### Training Data

Training data were collected from three sources: IEDB EL, MHCflurry Training, and Anthem Training.

#### IEDB EL

We collected positive MHC-I ligand assay results for linear peptides between length 7 and 25 with submission dates between 2013 and 2020 from the Immune Epitope Database (IEDB)^124^. Entries where the MHC allele type is ambiguous (for example “HLA-A2”) are excluded. The pMHC pairs are deduplicated so that each pMHC pair is unique in the dataset. For each entry in the curated dataset, we generated 99 decoy peptides of the same length that do not overlap with the positive one, where 44 decoys were randomly selected from the same source protein and the rest from the human reference proteome (UniProt accession UP000005640, accessed on October 30th, 2024). The final dataset contained 63,097,900 unique pMHC pairs spanning 191 MHC alleles, out of which 14 were non-human alleles.

#### MHCflurry Training

The MONOALLELIC dataset of MHCflurry^21^, which MHCflurry’s binding affinity (BA) predictor was trained on, was deduplicated in the same manner as above. It contained 13,182,467 pMHC pairs spanning 92 HLA alleles, out of which 124,579 pairs (0.95%) were positive.

#### Anthem Training

The entire training dataset of Anthem^48^ was obtained and deduplicated. Since this dataset only contains positive pMHC pairs, 99-fold artificial decoys are generated by randomly sampling human proteome, as the original dataset provides no information on source proteins. The final dataset contains 44,509,600 pMHC pairs spanning 112 HLA alleles.

### Evaluation Data

A total of six independent evaluation datasets were collected, including Khazan-Kost2022^49^, Forlani2021^50^, Kumar2022^125^, Khan2021^126^, Vadakekolathu2022^127^, and Miyata2022^128^. The first three datasets covered multiple HLA alleles, while each of the last three covered only one allele. We call them multiple-allele and single-allele datasets, respectively. Note that this is not the same as multiallelic and monoallelic data, which refers to how many alleles are in one entry; all of our evaluation datasets are monoallelic.

Entries in all datasets were deduplicated as mentioned before. All multiple-allele datasets were curated by IEDB^124^, while the single-allele datasets were obtained directly from their respective publications. Evaluation on these datasets were performed both before and after overlapping pMHC pairs with training data were removed. All datasets were originally positive-only, and negative peptide-HLA pairs were generated for each positive pair by randomly sampling 20 peptides of the same length from the human proteome.

### Comparison Models

Six models for predicting MHC-I antigen presentation were gathered as comparison methods, including NetMHCpan 4.1^25^, MHCflurry 2.0^21^, MixMHCpred 3.0^47^, Anthem^48^, TransPHLA^22^, and MHCSeqNet2^41^. The selected models encompassed a variety of methods, including scoring functions (Anthem), statistical modeling (MixMHCpred 3.0), traditional machine learning (Anthem), ensemble learning (NetMHCpan 4.1 and MHCflurry 2.0), and deep learning (TransPHLA and MHCSeqNet2).

#### NetMHCpan 4.1

This is one of the most popular tools for predicting antigen presentation by MHC-I alleles^25^. With an ensemble of 100 multilayer perceptrons (MLPs) each containing a single hidden layer, it predicts percentile ranks for EL and BA tasks simultaneously. The incorporated NNAlign_MA algorithm^129^ allows it to be trained on multiallelic data by iteratively deconvoluting multiallelic epitope presentation entries, offering consistent improvements over its previous version^130^. It encodes peptides as 9-mer cores and MHCs as 34-aa pseudosequences based on residues’ proximity to bound peptides^131^. This representation of MHCs as pseudosequences is borrowed by our model.

#### MHCflurry 2.0

This is a well-known model on making BA and EL predictions for MHC-I^21^. It consists of three predictors: BA, antigen processing (AP), and presentation score (PS). The BA predictor is an ensemble of 10 MLPs with varying architecture in terms of the number of linear layers, the size of layers, the extent of L1 regularization, and the presence of residual connections. The AP predictor is also an ensemble of 8 MLPs that mainly focuses on allele-independent prediction of proteasomal cleavage. Finally, the PS predictor combines the outputs of the previous two predictors through logistic regression. Both BA and AP predictors are trained on monoallelic data, while the PS predictor was trained on multiallelic data. It encodes peptides as 45-mers by concatenating left-aligned, centered, and right-aligned 15-mer representations, and MHCs as 37-mer pseudosequences similar to NetMHCpan^25^.

#### MixMHCpred 3.0

This method is based on modeling of HLA binding motifs and epitope length distribution by position weight matrices, correction factors, and small neural networks^47^. Position weight matrices are estimated from HLA ligand data, while correction factors are estimated from a set of 700,000 random peptides from the human proteome.

#### Anthem

This model has a two-layer structure: a scoring layer and an aggregation layer^48^. The scoring layer utilizes 5 distinct sequence scoring functions to generate a set of binding scores for a peptide sequence, while the aggregation layer combines these scores using an aggregating one-dependence estimator (AODE), a computationally cheap yet effective Bayes model^132^.

#### TransPHLA

This model makes use of the transformer architecture^133^. It first encodes peptide sequences and MHC pseudosequences^131^ separately, each using one transformer block, and then concatenates the latent representations before passing another transformer block and a MLP-based projection block that outputs class (binder vs. non-binder) probabilities. The method also comes with an automatically optimized mutated peptides (AOMP) program, which mutates peptides for improved presentation probability based on attention weights of the model^22^.

#### MHCSeqNet2

This model creatively applies sub-word-level representation learning similar to fastText^134^ to improve embeddings of HLA and peptide sequences. The learned HLA and peptide embeddings each passes through an MLP, and the hidden representations are concatenated and pass through another MLP.

### Model Training

EPIC was trained using PyTorch 2.5 on one NVIDIA RTX A6000 GPU with 48GB of graphic memory. Both encoders in the model were initialized using pretrained weights from ESM-2’s 8 million parameter version obtained from HuggingFace, while the projection layers were initialized randomly. In each encoder, the pretrained weights were finetuned using LoRA^45^ with rank=32 and alpha=64, while the projections were trained directly. The model was trained for 10 epochs in bfloat16 floating-point (bf16) using an Adam optimizer, a batch size of 8192, and a constant learning rate of 4×10^-4^ for both LoRA and MLPs. For contrastive learning, we utilized the recently proposed SupCon loss^43^, defined below:

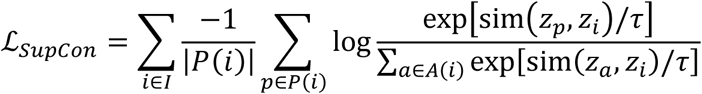

where *z* is the latent representation of a sample, *τ* is the temperature parameter, *I* is the set of all samples, *A*(*i*) = *I*\*i* is the set of all samples except sample i (sample i is called the “anchor”), *P*(*i*) is the set of samples that are considered positive given the anchor i, and sim(·) is a similarity measurement, for example Euclidean distance and cosine similarity.

Our setup was different from the original SupCon in that in the original case, the anchors and other samples were drawn from the same distribution; in other words, an anchor is itself a positive/negative sample for another anchor. However, in our case, as we were contrasting the embeddings between peptides and MHCs, which are from two different distributions, an MHC selected as the anchor would not become a positive or negative sample for other MHC anchors. In our implementation, we always treated MHCs as anchors because the number of peptides was far greater than that of MHCs.

For each batch, we retrieved one MHC as the only anchor, and a batch of N random peptides with their labels that were paired with this MHC in the training data as *A*(*i*). Only a single MHC per batch was retrieved because not every peptide in the training data was paired with every MHC, and thus the relationship between a randomly selected peptide and a random MHC might be unknown. We could assume that such an unknown pair has a negative relationship, as pMHC binding is highly specific^135,136^. However, we opted to not make such an assumption for model training because MHCs with similar binding specificity, for example HLAs within the same supertype, may bind to the same peptide, while the peptide could be recorded to bind to only one of the MHCs, causing EPIC to misclassify the rest pMHC pairs to be negative. This potential risk of misclassifications of unknown pairs has also been noted in other studies^137,138^.

The SupCon definition for each batch in our implementation becomes:

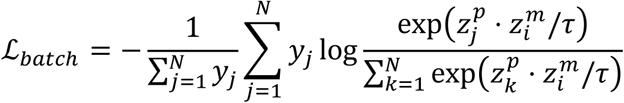

where *z_p_* and *z_m_* are normalized embeddings of peptides and MHCs, respectively, and *y* is the binary label of a peptide with respect to the chosen MHC. We used cosine similarity as the similarity metric and a temperature *τ* of 0.05.

### Evaluation Metrics

To comprehensively evaluate performance of the models, we tested them on the binary classification task of determining if a peptide-MHC pair is positive or negative using the following four metrics: AUROC, AUPRC, PPV, and BEDROC.

For PPV, we followed the practice of MHCflurry^21^, which defines PPV to be a measurement of how enriched in true positives the top predictions are and reflects how well the model ranks positive samples higher than negatives. A perfect classifier would produce a PPV of 1 (i.e. all true positives are enriched to the top predictions), while a random classifier would produce n/N, where n is the number of top predictions and N is the size of the dataset.

BEDROC^46^ is a popular metric for virtual screening that emphasizes early recognition, the ability of a model to rank positives near the top of predictions. This metric is chosen because pMHC binding prediction can be framed as a virtual screening problem where the task is to identify presenting peptides from a panel of candidates. We set BEDROC’s α parameter, which controls how sensitive this metric is to early candidates, to be 20, a commonly chosen value. It should be noted that BEDROC scores across different values of α cannot be compared^46^.

The evaluation was performed after overlapping pMHC pairs in the evaluation datasets with training data were removed. It should be noted that we only checked the train-test overlap against the training data of our model, and thus it is possible that some comparison methods have overlapping training data with the evaluation dataset, potentially putting our model at a disadvantage. For the three multiple-allele datasets, metric results were computed on a per-allele basis. Scores of EPIC were compared with those of every other model using P-values from two-sided Wilcoxon signed-rank tests on overlapping HLAs (i.e. the set of HLA supported by both EPIC and the comparison method being tested). We required that two sets of scores in the Wilcoxon test must contain at least 6 overlapping HLAs to make sure that the P-values are statistically sound.

### Pairwise Allele Correlation

For each HLA allele, we computed the amino acid frequency of its 9mer binding peptides at each peptide position. This produced a representation vector of length 180 (20 amino acids * 9 peptide positions). The correlation between two alleles was the cosine similarity between the representation vectors of the two alleles. For predicted pairwise correlation, a presentation threshold of 0.5% was used on the human dataset and 2% on the HIV-1 proteomes because in the latter case, not enough peptides are presented at the 0.5% threshold.

### HLA Motif Reconstruction

The full set of human HLA 9-mer ligands were downloaded from PeptideAtlas^139^. For each of A*02:52, B*67:01, and B*81:01, the top 2% ligands ranked by presentation were selected. A sequence logo was generated from each of these selected ligands.

### HIV Cross-Allele Epitope Scanning

Canonical proteomes of 10 HIV-I:M strains (taxonomy IDs: 11697, 11706, 388796, 11689, 388814, 388815, 388825, 388826, 388904, and 388907) were obtained from UniProt^140^. The proteomes were combined into one set of 87 unique proteins before being scored against the set of 795 HLA alleles for presentation, with a 0.5% threshold. Peptides were ranked by the number of bound HLA alleles as predicted by EPIC. Proteomes of HIV-1:M variants and the LANL HIV Immunology Database (available at https://www.hiv.lanl.gov/content/immunology) were searched for the presence of these peptides.

### Population Data Collection

HLA frequencies among various populations were collected from Allele Frequency Net Database (AFND)^141^ and were filtered to include only the alleles that were among the 795 alleles with well-defined supertypes collected before. To ensure the quality of the studies, we only collected USA NMDP studies plus three other large-scale studies in Europe. The studies were grouped by race/ethnicity for the US case or by geographical regions for the global case. Sizes of the underlying populations (not the sample sizes of the AFND studies) were collected from authoritative sources, including US Census, Statistics Canada, Instituto Nacional de los Pueblos Indígenas (INPI, Mexico), World Bank, and United Nations.

### HIV Epitope Coverage Calculation

Each group’s HLA frequencies were computed as an average of the frequencies of the group’s populations, weighted by the population sizes; similarly, overall HLA frequencies were computed as an average of the frequencies of all groups weighted by population sizes of the groups. If an allele did not appear in a population, its frequency is assumed to be 0. Then, for one group and for the overall case, the coverage of an epitope was computed as:

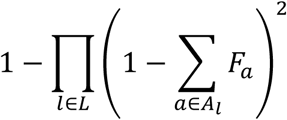

where *L* is the set of locus for HLA-I, namely HLA-A, -B, and -C, *A_l_* is the set of HLA alleles with locus l that present the epitope, and *F_a_* is the frequency of allele a in the group.

### HIV Epitope Conservation Calculation

HIV variant prevalence data were collected from a study by Kline et al. for the US case and from another study by Khalid et al. for the global case. Conservation of an epitope was computed as the proportion of the 10 HIV variants whose proteomes contain the epitope, weighted by the variant’s prevalence in the population.

### Optimal HIV Epitope Set Selection

The set of available HIV epitopes was first filtered so that each remaining epitope has at least 40% conservation and at least 30% coverage for at least one population group. The optimal set of epitopes was selected using an iterative, beam search-based algorithm. In each iteration, the top few epitopes that have the most potential to maximize the cumulative coverage for the overall population (US or global) were selected. Specifically, for each candidate epitope set in the beam and for each unused epitope for this candidate set, we first compute a hypothetical cumulative coverage if it were to be added into the current candidate set. We then add the *k* unused epitopes with the highest hypothetical cumulative coverage into the candidate set to create *k* new candidate sets. Finally, we pool all the new candidate sets across all k beams and select the top k new candidate set as the beam for the next iteration. When the algorithm reaches 8 iterations, we stop and take only the top candidate set as the optimal epitope set. The cumulative coverage was computed in the same way as the coverage of an individual epitope, except that *A_i_* is now the set of HLA alleles that present at least one of the epitopes in the selected set.

### Human Somatic Mutation Scanning

Human protein sequences were retrieved from the Ensembl database^142^. Human somatic missense mutations were retrieved from the COSMIC database^143^ and cleaned. The cleaned set contained 3,662,403 entries. For ease of computation, we further removed entries where the protein length is shorter than 19 amino acids and the mutation position is within 9 amino acids of the beginning or the end of the protein. The final set contained 3,558,161 unique mutations. For each missense mutation, all peptides that could contain the mutation position, including both wild-types and mutants, were scored against the set of 795 HLA alleles for presentation. To analyze the effect of missense mutation on peptide presentation, we filtered out mutations where the mutant had a rank less than or equal to 0.5% and the corresponding wild-type had a rank greater than 2% (or vice versa) in at least 5% (16) of the HLA alleles collected. Around 6% of mutations satisfied this criterion. For efficiency, we randomly selected 100,000 mutations from the filtered list for analysis. For each mutation, the presentation rankings of all wild-type and mutant peptides containing the mutated amino acid (up to 9 such peptides) were computed against all 795 HLA alleles. The effect of mutation on presentation rankings was aggregated by wild-type-mutant amino acid pairs and by HLA supertypes. Wild-type-mutant amino acid pairs that contained less than 10 mutations were dropped. In addition, well-known missense mutations in selected oncoproteins and tumor suppressor proteins were closely examined using a 2% presentation threshold for both wild-type and mutant.

### Computational Cross-Reactivity Candidate Discovery for WT1 and MART1 Epitopes

The presentation rankings of the full set of human peptides against HLA-A*02:01 were computed from pre-computed embeddings directly. The peptides were filtered at a threshold of 10% to minimize the number of potential false negatives. The filtered peptides were ranked by sequence similarity to the WT1 and MART1 epitopes, RMFPNAPYL and ELAGIGILTV respectively, using a BLOSUM62-based scoring function proposed by Frankild et al.^83^, and the top 5000 peptides were kept as computational candidates (the candidates may not be unique at this stage). Five comparison methods, namely NetMHCpan 4.1^25^, MHCflurry 2.0^21^, MixMHCpred 2.2^144^, MixMHCpred 3.0^47^, and MHCfovea^42^, were applied to validate the candidates. Those predicted to be presented by HLA-A*02:01 by at least two methods were kept. This resulted in 1000 unique candidates for WT1 and 791 for MART1.

### Scanning Time

To compare the computation time of the models in realistic settings, the wall clock running time for scanning both the full COSMIC dataset and the whole human proteome against the full set of 795 HLA alleles was measured for EPIC and all comparison models. If the time needed for a model to scan the complete dataset was too long, the scanning would be performed on a series of subsets of the dataset to linearly extrapolate the time needed for the complete dataset. The scanning time was then corrected to account for unsupported alleles of each model.

### Method Evaluation and Embedding Analysis on Experimental Cross-Reactivity Dataset

Three published computational cross-reactivity discovery methods, namely Frankild^83^, CrossDome^95^, and sCRAP^94^, in addition to our pipeline, were benchmarked on the WT1-derived HLA-A*02:01 epitope (RMFPNAPYL). Frankild, essentially a sequence similarity algorithm, was run on the entire set of human peptides because, unlike the other two methods, this method does not come with its own peptide database. CrossDome has a “TCR” mode and a “biochemical” mode, which provided different results^95^. Thus, these two modes were treated as different methods. The top 1000 candidates predicted by each method were examined for presence of experimentally discovered cross-reactive peptides.

Embeddings of the WT1 target, experimental peptides, and the top 1000 candidates predicted by each method were computed by EPIC and subject to UMAP clustering (n_neighbors=150, min_dist=0.1, spread=1.0). The peptides were grouped by whether or not they were within the clusters containing experimental cross-reactives. A sequence logo of each group was plotted to examine the difference in motifs.

Embeddings of the WT1 target, experimental peptides, the top 1000 candidates predicted by EPIC, 1000 random human peptides, and 1000 artificial negatives were computed by EPIC, native ESM-2^44^, and BLOSUM62, respectively. Artificial negatives were generated by replacing both anchor residues at P2 or P9, plus up to five other residues, with a different amino acid on the WT1 target sequence. Every replacement amino acid must have a relatively high BLOSUM62 substitution score with respect to its original residue. We then randomly selected 1000 generated peptides whose sequence similarity scores were at least 0.73 as the set of artificial negatives. This ensured that the artificial negatives had high sequence similarity to the WT1 target but were unlikely to be presented by HLA-A*02:01. For BLOSUM62, the embedding of an amino acid is a vector of length 20 containing the substitution scores between it and all amino acids including itself, and the embedding of a peptide is the concatenation of amino acid embeddings, a vector of length 180. The embeddings were clustered by UMAP (n_neighbors=300, min_dist=0.1, spread=1.0).

### Cell lines and cell culture

Jurkat and NFAT-GFP Jurkat reporter cells were cultured in R10 medium consisting of RPMI-1640 (Thermo Fisher Scientific) supplemented with 10% fetal bovine serum (Genesee Scientific) and 1% penicillin–streptomycin (Thermo Fisher Scientific). HEK-293T and HLA/TAP DKO HEK-293T cells were maintained in D10 medium consisting of DMEM (Thermo Fisher Scientific) supplemented with 10% fetal bovine serum (Thermo Fisher Scientific) and 1% penicillin–streptomycin (Thermo Fisher Scientific). All cells were cultured at 37 °C in a humidified incubator with 5% CO₂.

### Construction of synthetic antigen–binding receptor (SABR) plasmid pool

Single-chain constructs encoding an ESP3I restriction site, peptide placer, β2-microglobulin, and HLA were generated in-house. The CD3ζ and CD28 signaling domains were amplified from a CD19-CAR construct using primers CD3-fwd and CD3-rev. Full-length SABR constructs were assembled using HiFi DNA assembly mix (New England Biolabs). To clone individual epitopes into the SABR vector, plasmids were linearized by ESP3I digestion (New England Biolabs) and gel-purified (New England Biolabs). Peptide inserts were introduced using two overlapping single-stranded oligonucleotides (Oligo-Insert-Fwd and Oligo-Insert-Rev; IDT) encoding the epitope sequence and vector homology arms. The annealed oligonucleotides were amplified by PCR (New England Biolabs), purified (Zymo Research), and cloned into the linearized SABR backbone using HiFi DNA Assembly (New England Biolabs). All constructs were transformed into chemically competent E. coli (Zymo Research) and plated on LB agar supplemented with 100 µg ml⁻¹ carbenicillin (Thermo Fisher Scientific). Individual colonies were expanded in liquid culture, and plasmid DNA was isolated using a QIAprep Spin Miniprep Kit (QIAGEN). All constructs were verified by whole-plasmid sequencing (Plasmidsaurus).

### Generation and cloning of SABR peptide libraries

Peptide libraries were designed by selecting the top 772 or 915 epitopes ranked by EPIC score and predicted strong MHC binding across models. Protein sequences were reverse-translated into nucleotide sequences using the most abundant codon for each amino acid with the TWIST codon optimization tool (Twist Bioscience). Oligonucleotides encoding peptide inserts with vector overlap regions were synthesized as pooled single-stranded DNA libraries (Twist Bioscience). Oligonucleotide pools were PCR-amplified and cloned into the SABR vector using HiFi DNA Assembly (New England Biolabs). Assembled plasmid libraries were introduced into electrocompetent bacteria (Biosearch Technologies) by electroporation using a 0.1 cm cuvette (1.8 kV, 5.5 ms) on a Bio-Rad MicroPulser electroporator. To preserve library diversity, transformed bacteria were recovered directly into 100 mL liquid cultures and grown overnight. Plasmid DNA containing the SABR peptide libraries was purified using a QIAGEN Plasmid Plus Midi Kit (QIAGEN). Library integrity and insert representation were verified by Sanger sequencing (Azenta) and deep sequencing by Novogene.

### Lentiviral production and transduction

Lentiviral vectors encoding single or pool pMHC-SABRs or de novo binders were produced as follows. Briefly, 6 × 10⁶ HEK-293T cells were plated in 10-cm dishes and transfected after 15 hr with plasmids encoding VSV-G, Pax2, and either single or pool pmhc-SABR or binder constructs (binder plasmids kindly gifted by the David Baker Lab) using polyethyleneimine in Opti-MEM (Thermo Fisher Scientific). Viral supernatants were collected at 48 h and 72 h post-transfection, concentrated 20-fold (Takara Bio), and stored at −80 °C. Jurkat or NFAT-GFP Jurkat cells (10 × 10⁶ per well) were transduced with concentrated lentivirus in 6-well plate or 25ml flask at low MOI and cultured for three days prior to sorting with BFP or anti-HLA-A2-PE/Cy7(biolegend) and put on puromycin selection at 2ug/ml for 10 days.

### Co-culture assays, flow cytometry and FACS sorting

For SABR or binder signaling assays, 5 × 10⁴ SABR transduced NFAT-GFP Jurkat cells were cocultured with an equal number of transduced binder-expressing Jurkat cells in 96-well round-bottom plates for 6 h. Cells were stained with anti-HLA-A2-PE/Cy7 or anti-CD69-PE antibodies (BioLegend) and analyzed on a BD FACSCanto II flow cytometer (Becton Dickinson). For SABR library screens, 2 × 10⁶ SABR-expressing Jurkat NFAT-GFP cells were cocultured with 2 × 10⁶ binder-expressing Jurkat cells per well in 6-well plates. After 6 h, cells were harvested and GFP+ cells were sorted using a BD FACSAria I (Becton Dickinson).

### Antigen enrichment, amplicon sequencing, and data analysis

Genomic DNA was extracted from sorted cells immediately using the Quick-DNA Miniprep Kit (Zymo Research) per manufacturer’s protocol. Peptide-encoding regions of the integrated SABR constructs were amplified through 3 rounds of PCR. First, we enriched the pHLA fragments from genomic DNA by 20 cycles of PCR (98°C for 5 min, then 20× of 15 s at 98°C, 30 s at 58°C, 30s at 72°C, and 60 s at 72°C) with 1.0 µM primers of GH_sp_nested1_Fw (ccaccatggcgacgggttca) and huB2m_PCR_mid_rev (gtacaagagatagaaagaccagtccttgctga). After size selection by 1X SPRI beads, 2 µl of elution was used for the second round of PCR with 1 µM nested primer containing Illumina adapters P7_Tru_GH_HLA_fw (GTGACTGGAGTTCAGACGTGTGCTCTTCCGATCTgttacaggagggctcggca) and P5_TruS_b2m_rev (ACACTCTTTCCCTACACGACGCTCTTCCGATCTgaaagacaagtctgaatgctccact) (98 °C for 5 min, then 10× of 15 s at 98°C, 30 s at 58°C, 30s at 72°C, and 60 s at 72°C). The above primers were designed in a way compatible with the dual index used in Illumina sequencing platforms. The final libraries were obtained by a third round of index PCR with Illumina Truseq-based index primers (98 °C for 45s, then 5× of 20 s at 98 °C, 30 s at 54 °C, 30s at 72°C, and 60 s at 72 °C). The libraries were sequenced on NovaSeq X Plus Series as paired-ended 150bp sequencing with sequencing depth > 1e5 reads per antigen. Sequencing data were obtained as FASTQ files and processed to extract peptide reads, which were mapped to the reference peptide library. Peptide enrichment was calculated by comparing read count frequencies from sorted populations to those from the unsorted input library using geometric mean of fold change. Statistical significance was determined by calculating p-values for each peptide followed by false discovery rate (FDR) correction for multiple hypothesis testing. Sorted library data were further compared with sorted coculture controls to identify peptides specifically enriched in a binder-dependent manner. We developed a computational pipeline to quantify peptide sequence read counts from raw NGS data. To identify and extract peptide-coding regions, the pipeline used defined 5′ and 3′ flanking sequences as anchors and extracted the intervening peptide-coding sequences. The frequency of each unique peptide sequence was determined by counting its occurrences across all reads. The proportion of peptide sequences was then calculated by dividing each peptide’s count by the total number of reads containing valid peptide sequences. The fold difference (FD) of each peptide *i* was calculated as:

> FD_i_ = Proportion in sorted library / Proportion in input library

The enrichment score (ES) for each peptide was obtained by computing the geometric mean of *FD* values across three biological replicates.

To assess the statistical significance of ES, a null distribution was generated via 1,000,000 within-replicate permutations. The empirical p-value was then calculated as:

> *p* = Number of permutated ES values>=observed ES / 1000000

where *p* represents the probability of observing an enrichment score as extreme as the observed ES under the null hypothesis. To account for multiple hypothesis testing, p-values were adjusted using the Benjamini-Hochberg (BH) method.

### Statistical analysis

Flow cytometry plots were analyzed on FlowJo. Statistical analyses for cell study were generated by GraphPad Prism. Graphical representations were generated with GraphPad Prism, BioRender, draw.io, and Python’s matplotlib package. Sequence logos were plotted with WebLogo 3.0^145^.

