## Supplementary Figures for "Contrastive Dual Encoders Enable Ultrafast Proteome-Wide Antigen Presentation Prediction across Population-Scale HLA Diversity"

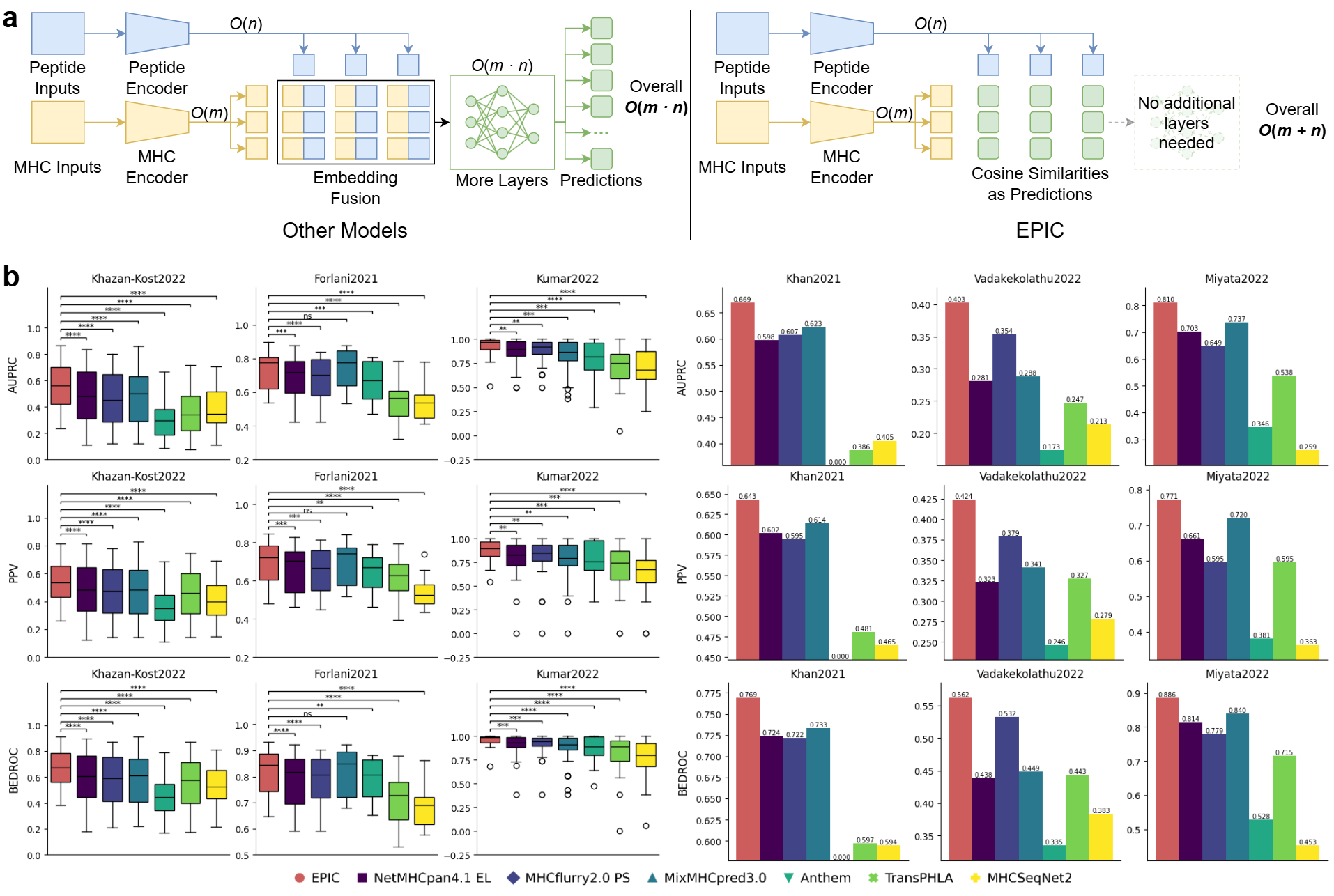

**Figure S1.** a, Comparison of EPIC with other typical neural network models on the peptide presentation prediction task. b, Additional benchmark results of EPIC and six comparison models on six independent evaluation datasets. Statistical significance of performance difference in the three multi-allelic evaluation datasets was assessed by two-sided Wilcoxon signed-rank tests. Significance level marks: ns P ≥ 0.05; * P < 0.05; ** P < 0.01; *** P < 0.001; **** P < 0.0001.

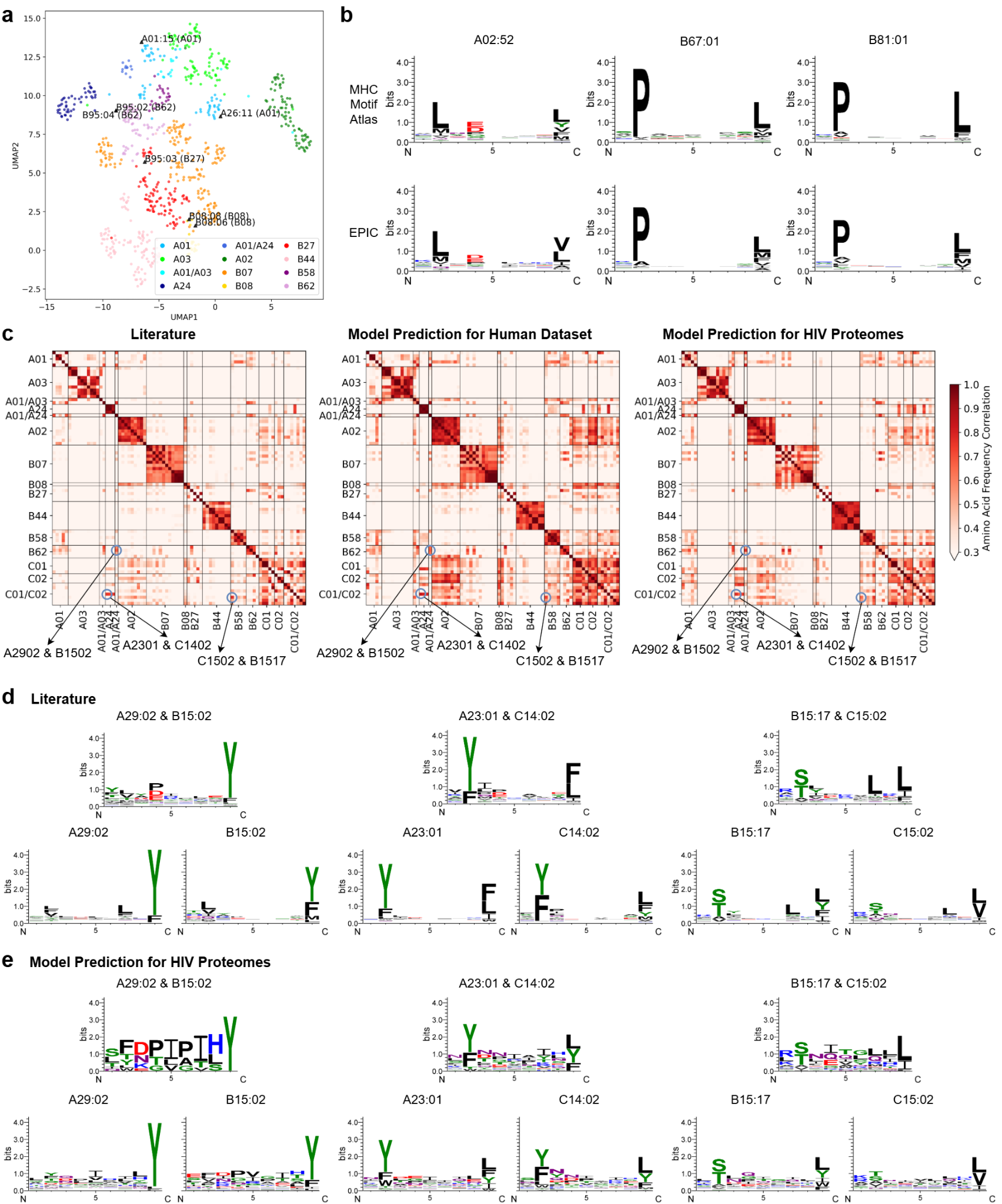

**Figure S2.** a, Supertype prediction of seven HLA alleles (marked in black) whose pseudosequences are unseen to EPIC. b, Predicted binding motifs of three alleles unseen to EPIC, compared to corresponding reference motifs recorded in MHC Motif Atlas^52^. c, Pairwise allele correlation reported by Sarkizova et al.^53^ (left), predicted by EPIC using the same peptidome dataset (middle), and predicted by EPIC via scanning of combined HIV-1 group M proteome (right). Three pairs of alleles are marked for demonstrating their common submotifs. A 2% threshold is used for HIV to determine presentation because there are too few peptides that passed the usual 0.5% threshold. d-e, Common submotifs of three pairs of alleles built by peptidome dataset in the peptidome dataset (d) and predicted by EPIC on a combined proteome of 10 HIV variants (e). For each pair of alleles, the top plot shows the shared motif of two alleles, while the bottom two plots show the motifs of each individual allele.

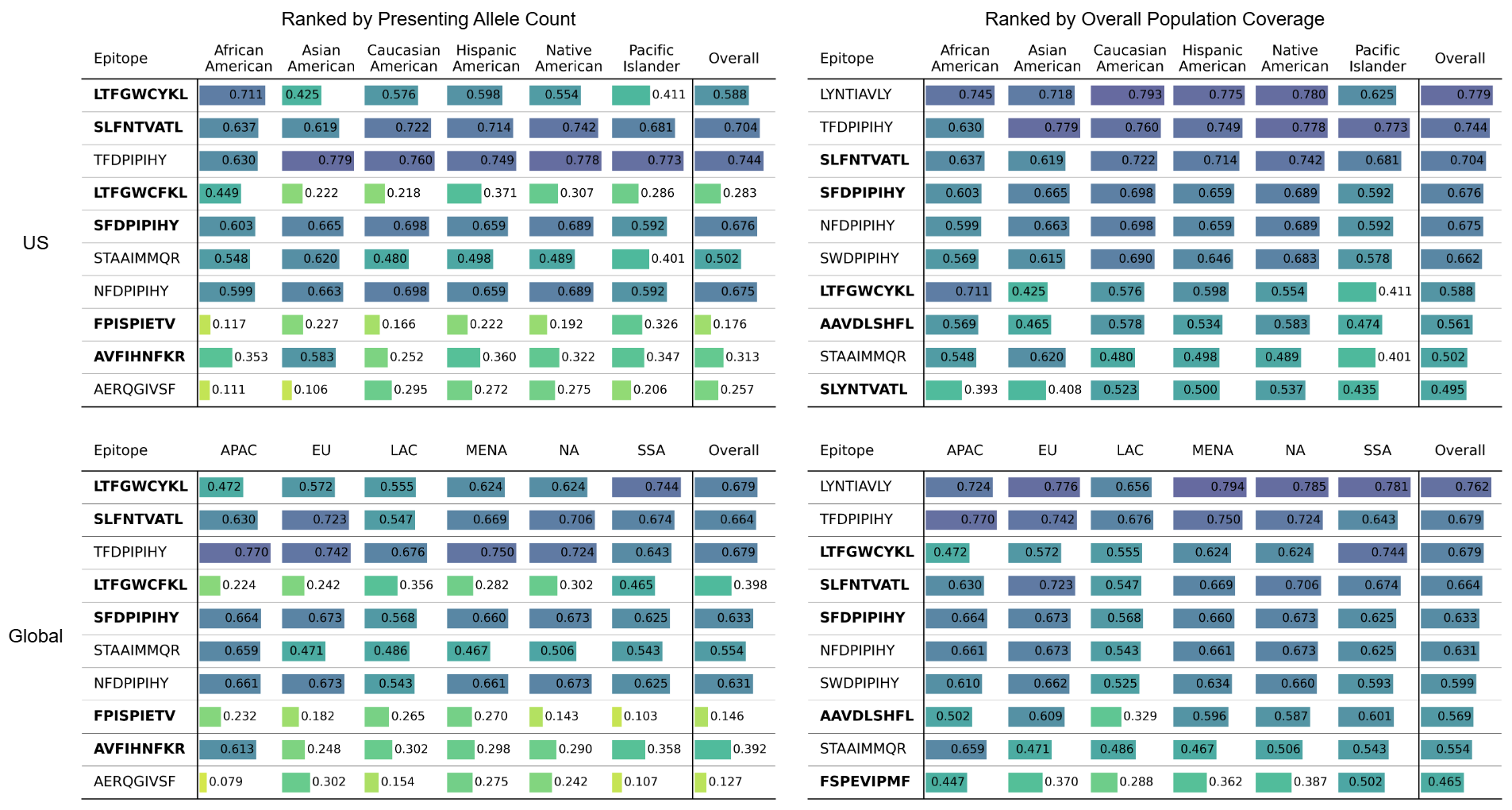

**Figure S3.** Top 10 predicted cross-allele peptides from multiple HIV-1 group M proteomes, ranked by the number of predicted presenting alleles and by overall population coverage in the US and globally, respectively. Peptides reported in the LANL HIV Immunology Database are bolded. Abbreviations: APAC: Asia and the Pacific; EU: Europe; LAC: Latin America and the Caribbean; MENA: Middle East and North Africa; NA: North America; SSA: Sub-Sahara Africa.

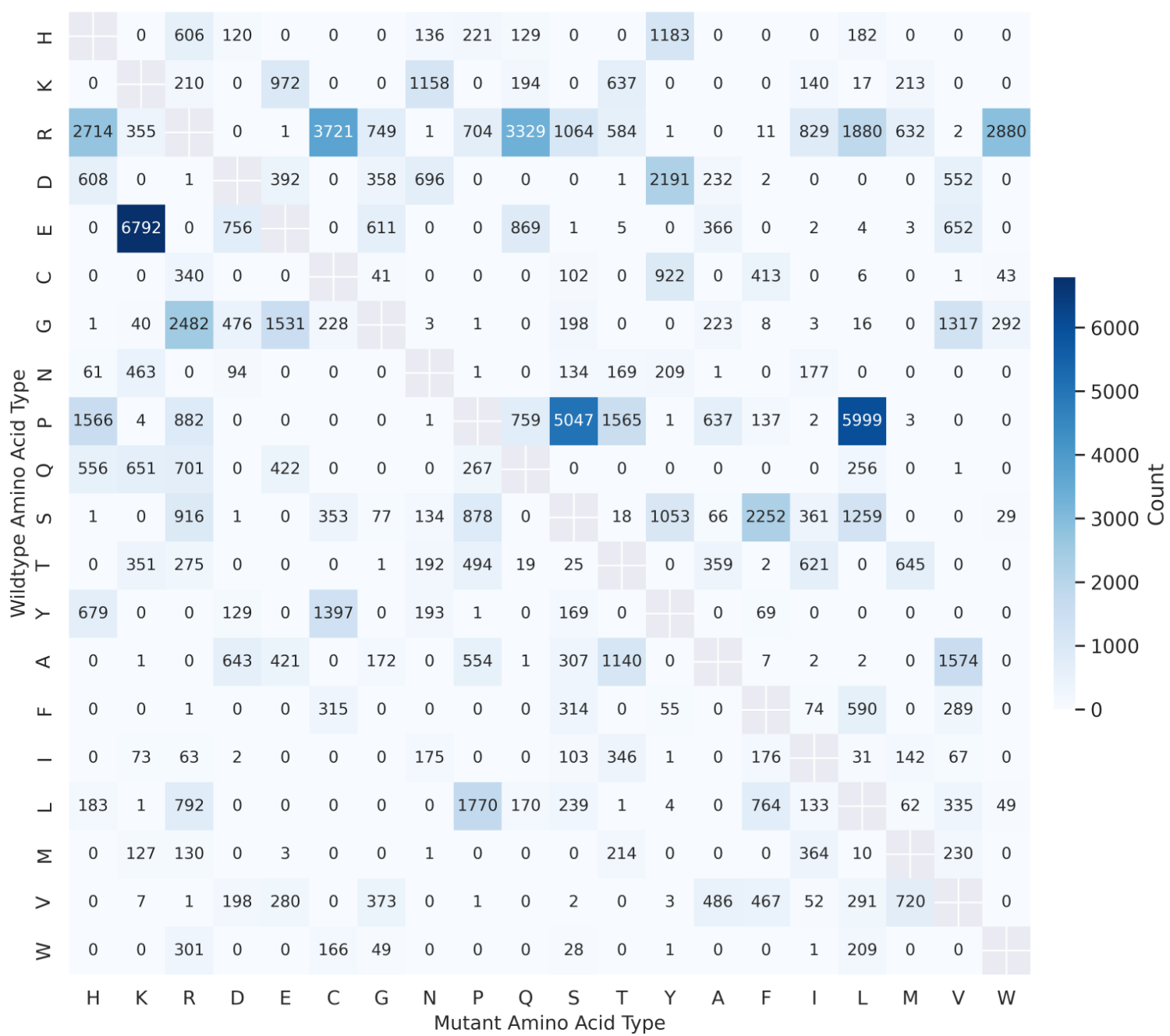

**Figure S4.** Distribution of the 100k randomly selected human somatic missense mutations from the COSMIC database.

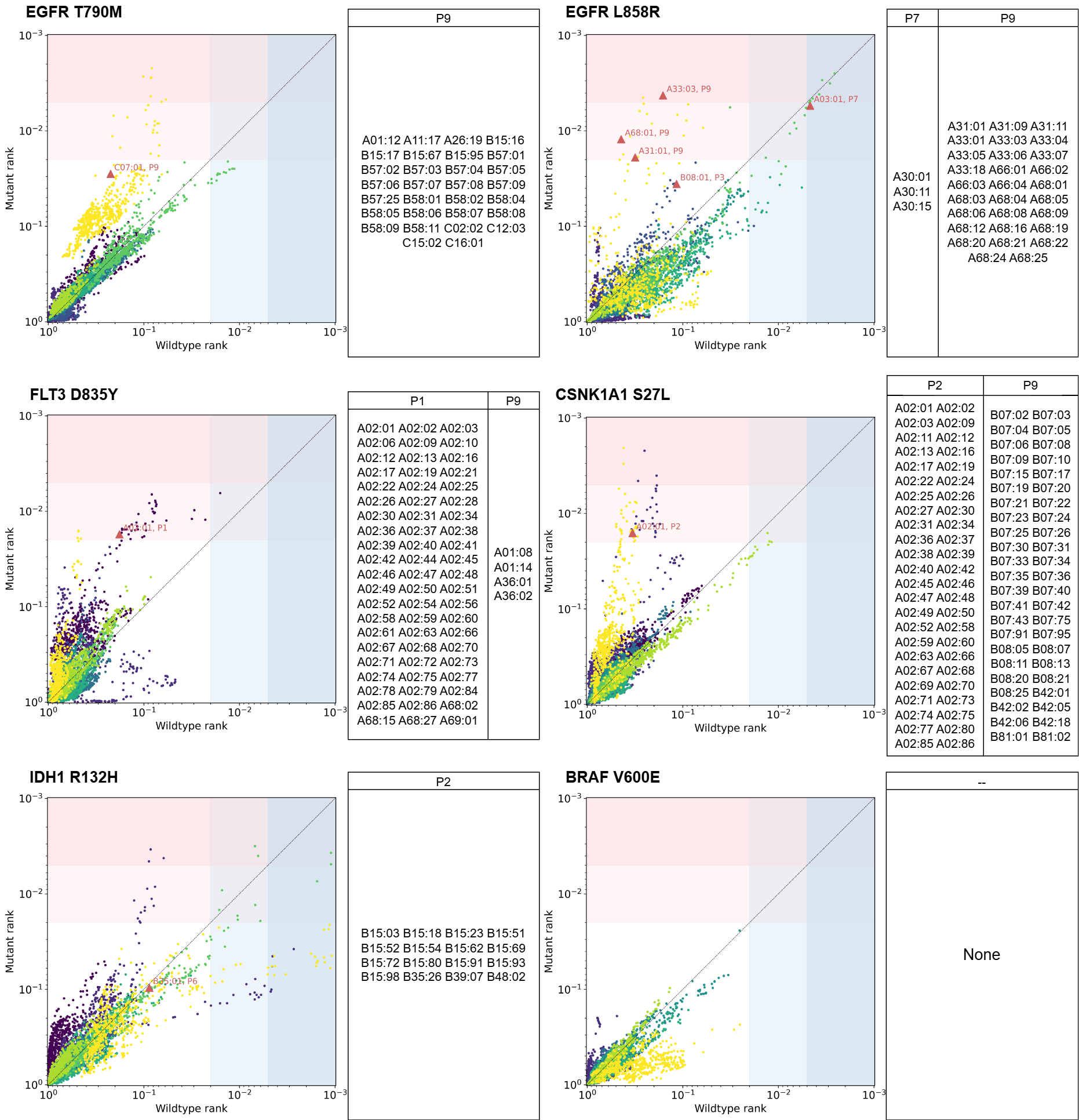

**Figure S5.** Predicted mutant versus wildtype presentation rankings for six mutations. Scatterplot shows presentation rankings for that mutation at each peptide position against each HLA allele, colored by peptide position. HLA-mutant pairs reported in the literature are marked with red triangles. HLA alleles that are predicted to present the mutant but not the wildtype peptide at the 2% threshold, as well as the peptide position of the mutation, are listed on the right of the corresponding scatterplot.

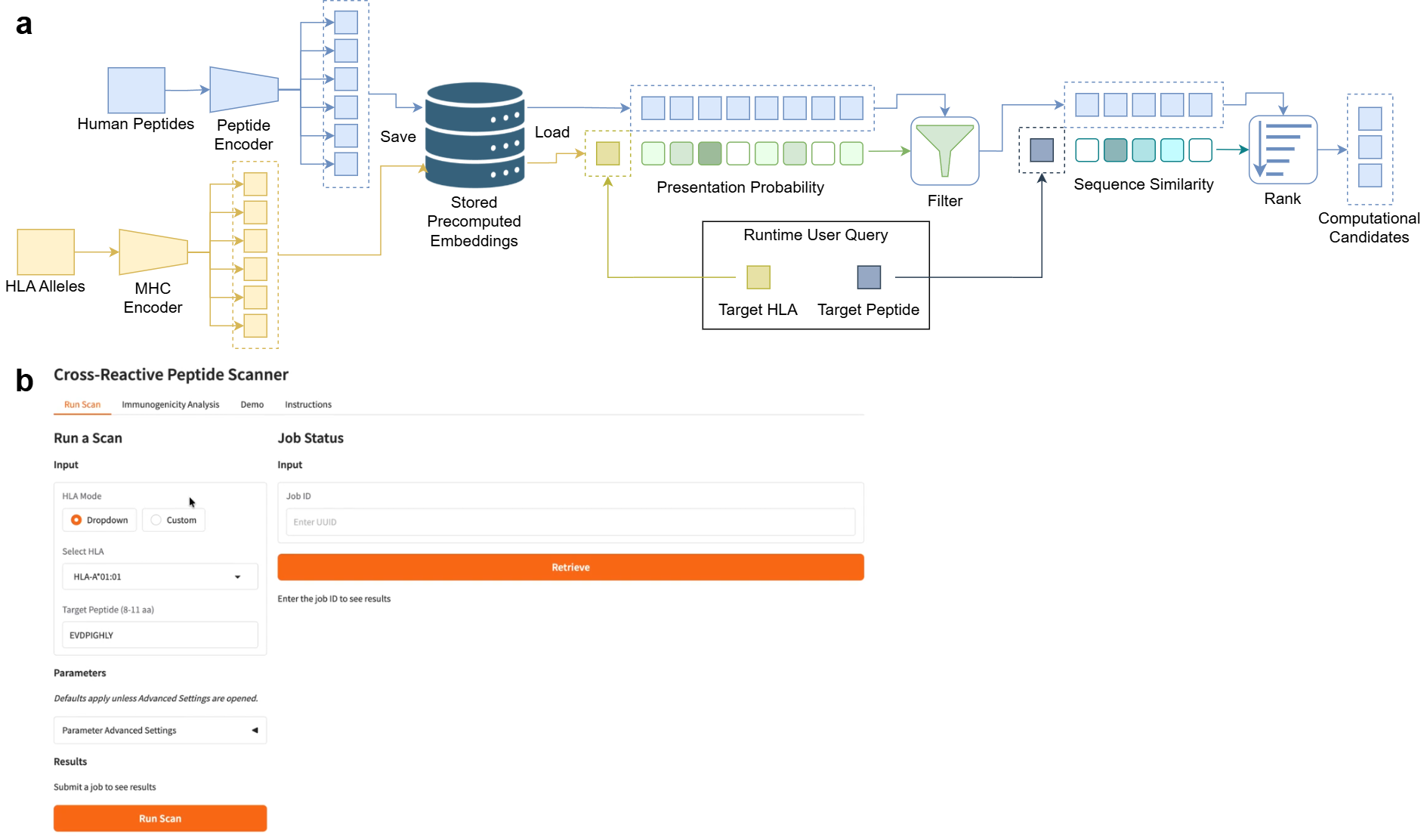

**Figure S6.** a, Workflow of cross-reactivity discovery web tool. Embeddings of human peptides and HLA alleles were pre-computed beforehand, and simply loaded at runtime to improve screening efficiency. b, Screenshot of the web interface of the cross-reactivity discovery pipeline.

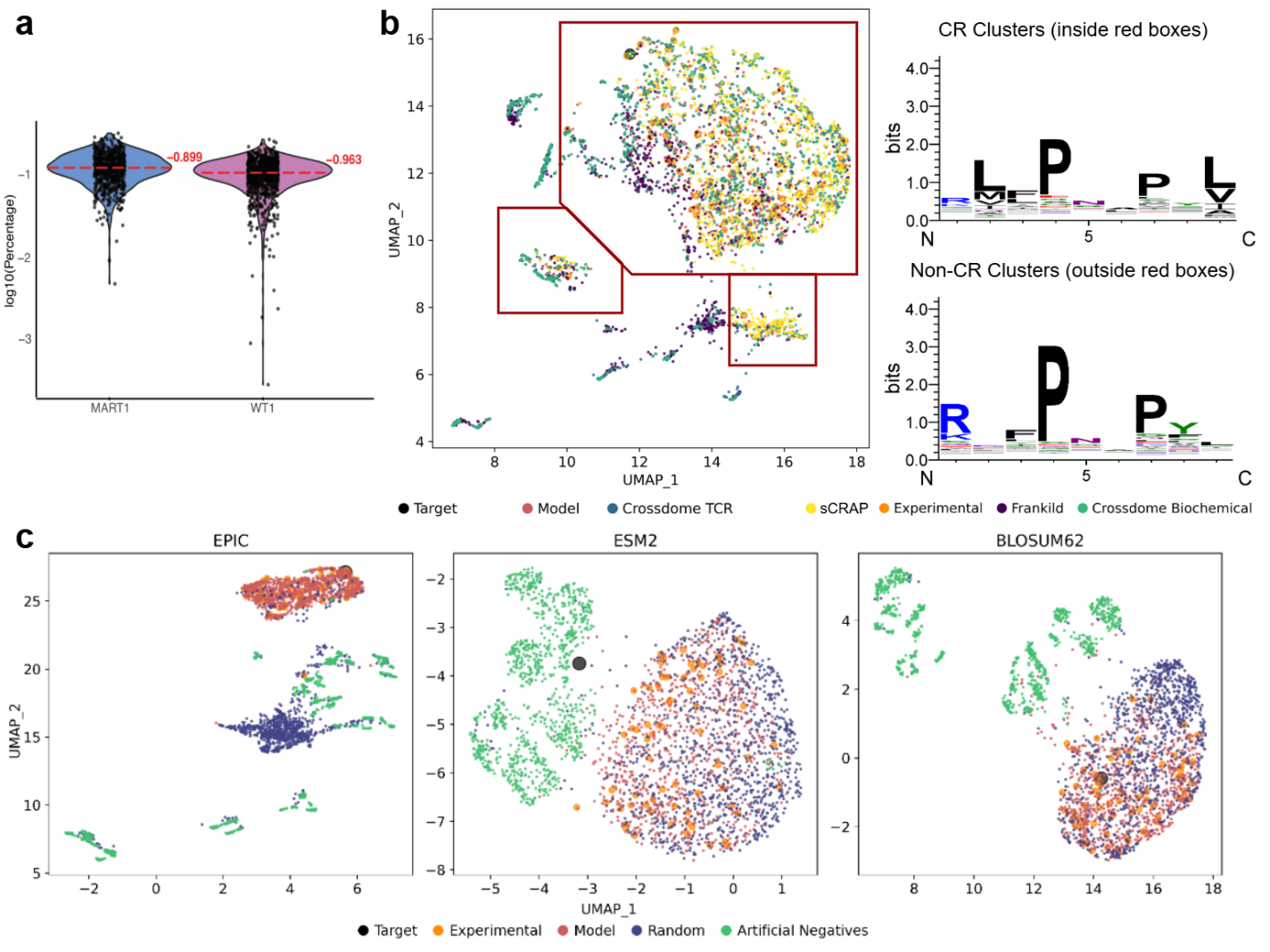

**Figure S7.** a, Violin plots showing distribution of peptide abundances in the MART1 (772 peptides) and WT1 (915 peptides) libraries, demonstrating near-uniform peptide representation (median 0.126% and 0.109% per peptide, respectively. b, UMAP clustering of the WT1 target, experimentally validated cross-reactive peptides, and top 1000 computational candidates predicted by EPIC, Frankild^83^, Crossdome (TCR and Biochemical modes)^95^, and sCRAP^94^. Clusters in red boxes (CR clusters) contain experimental cross-reactive peptides while other clusters (non-CR clusters) do not. The overall motifs of CR and non-CR clusters are plotted as sequence logos. c, UMAP clustering of the WT1 target, experimental cross-reactive peptides, computational candidates by EPIC, random human peptides, and artificial negatives.
